# Pre-anthesis phases of wheat differ in their genetic and environmental control: implications for the critical period

**DOI:** 10.64898/2026.11.26.769539

**Authors:** Franklin Santos, Daniel Calderini, Sadi Werner, Luciano Cabrera, Daniela Bustos-Korts

## Abstract

Grain number in wheat (*Triticum aestivum* L.) is determined during the critical period (CP) before anthesis, but whether the CP phase can be genetically dissected from earlier pre-anthesis development remains unresolved. We divided pre-anthesis development into phases defined by the thermal durations from stem elongation (Z31), flag leaf emergence (Z39), and booting (Z45) to anthesis (Z65) in 182 bread wheat genotypes, reclassified by growth habit using PCR markers for *VRN*, *Ppd*, and *Eps* loci, under four controlled photoperiod × vernalization treatments and four field sowing environments. We combined variance components, genome-wide association studies (GWAS), and phyllochron analysis. Z31–Z65 was the most responsive to photoperiod and vernalization, mainly before flag leaf emergence, and its heritability was 0.16 in the controlled environment and 0.69 in the field. Z39–Z65, an operational proxy of the CP, did not differ among growth habits in the controlled environment, but under optimal sowing windows it was 59–68 °Cd longer in winter and facultative genotypes than in spring genotypes, and it remained nearly constant in facultative genotypes across sowing dates (254 vs. 250 °Cd) despite a large difference in Z31–Z65 (812 vs. 424 °Cd). Z39–Z65 was dominated by residual variance (heritability 0.05–0.33), whereas Z45–Z65 had moderate, more stable heritability (0.43–0.46). Phyllochron was associated with phase duration in an environment-dependent manner. GWAS detected mostly environment-specific associations and a common-effect region on chromosome 3A. The CP phase thus showed a distinct balance of genetic and environmental variance but only a partly distinct genetic architecture.

## 1. Introduction

Grain yield in wheat (*Triticum aestivum* L.) is mainly determined by grain number per unit area (GN), which accounts for most genetic yield gains achieved in recent decades (Carrera et al., 2024; Fischer et al., 2024). GN is established primarily through floret development and survival during the critical period (CP), when spike growth and dry matter accumulation determine how many fertile florets are available at anthesis (Fischer, 1985; Fischer et al., 2024). Because this period is highly sensitive to the environment, GN potential is enhanced when spike development coincides with favorable conditions, whereas water deficit and high temperatures during reproductive development impair floret development, ovule fertilization, and grain set, causing substantial yield losses (Bicego et al., 2026; Prasad and Djanaguiraman, 2014; Senapati et al., 2026). Even brief episodes of heat or drought can have high impact at these sensitive period (Ding et al., 2026; Kim et al., 2024). Therefore, flowering time is a key adaptive trait because it determines when CP occurs relative to seasonal conditions (Hu et al., 2022). Understanding the processes that regulate flowering time is thus relevant not only for adapting wheat to contrasting environments but also for identifying opportunities to increase GN through developmental modifications by breeding (Wingler and Soualiou, 2025).

The physiological basis of CP is closely associated with the duration of spike growth before anthesis. Stockman et al. (1983) proposed this concept, and Fischer (1985) further developed it by linking GN to spike dry matter accumulation, which supports floret survival and determines final spike fertility. Fischer et al. (2024) defined the duration of the spike growth period (Ds) as the phase from flag leaf emergence to first anthesis in 50% of the culms (FLE50–An50), which encompasses most of the spike dry matter accumulation. Expressing development in thermal time units accounts for the effect of temperature (González et al., 2002; Slafer and Rawson, 1995), but not for that of photoperiod, as extended photoperiods during stem elongation accelerate development in photoperiod-sensitive genotypes and shorten the time available for spike growth (González et al., 2005). This shortening reduce spike dry weight at anthesis, fertile floret number, and ultimately, GN, as shown under both field and controlled-environment conditions (Fischer, 1985; Fischer et al., 2024; González et al., 2003; Whitechurch and Slafer, 2002). The magnitude of this response depends on the genotype’s photoperiod sensitivity, so environmental regulation of CP cannot be separated from genetic background (Pérez-Gianmarco et al., 2019, 2018). Vernalization also regulates flowering time by modifying the developmental response to temperature, particularly in winter and facultative wheats (Bloomfield et al., 2023; Davidson et al., 1985). Modifying photoperiod sensitivity specifically during stem elongation has therefore been proposed as a way to lengthen the CP without altering anthesis date (Slafer et al., 2001).

The genetic regulation of wheat flowering time is relatively well characterized, particularly through the major loci controlling photoperiod sensitivity (*Ppd-1*), vernalization requirement (*Vrn-1*), and earliness *per se* (*Eps*) (Gomez et al., 2014; Hyles et al., 2020; Worland, 1996). However, similar time to anthesis does not necessarily imply similar development trajectories during the preceding phases. Slafer and Rawson (1996) showed that pre-anthesis phases differ in their sensitivity to environmental cues, allowing genotypes reaching anthesis at similar times to allocate different proportions of their developmental cycle to individual phases. In wheat, these phases encompass leaf and spikelet initiation, followed by stem elongation, during which spike growth and floret development take place (Roychowdhury et al., 2023). The duration of leaf and spikelet initiation and stem elongation varies among genotypes and environments, and their relative contributions to spike development and GN differ across growing conditions. Phyllochron, defined as the thermal time between successive leaf appearances, provides a complementary measure of developmental rate during the vegetative phase (Kirby, 1995; Xue et al., 2004). Its characterization alongside pre-anthesis phase duration may help distinguish differences in leaf appearance dynamics from variation in the duration of subsequent developmental phases.

Despite these considerations, whether genetic variation in the duration of one pre-anthesis phase is associated with that of other phases, especially the critical period phase, remains unclear. Genotypic differences in CP duration have been related to photoperiod sensitivity and *Ppd-1* alleles; however, direct selection for longer CP duration in elite populations has generally shown low heritability and limited genetic progress (Borràs-Gelonch et al., 2012; Dreisigacker et al., 2021; Fischer et al., 2024; Quail et al., 1989). One possible explanation is that variation in the CP phase is partly constrained by or shares genetic control with other components of pre-anthesis development. Previous studies have quantified or mapped the duration of pre-anthesis phases in experimental populations (Borràs-Gelonch et al., 2012; García et al., 2011; Sanna et al., 2014), and genome-wide association studies (GWAS) have identified loci for heading date in wheat (Zanke et al., 2014); but, to our knowledge, the phase associated with the CP has not been dissected in a diverse panel of elite germplasm. GWAS combined with multi-environment models (Malosetti et al., 2013) offers the opportunity to determine whether the genetic architecture of developmental duration is shared among phases or involves partially distinct genomic regions, and whether it is stable or environment-specific. Evaluating associations separately for phases encompassing stem elongation, the CP phase, and late spike development may therefore clarify whether genetic regulation is consistent across pre-anthesis development or differs among the pre-anthesis phases.

In this study, we investigated genetic and environmental variation in the duration of pre-anthesis developmental in bread wheat, with particular emphasis on the CP phase, operationally defined as the thermal time from flag leaf emergence (Z39) to anthesis (Z65) (Fischer et al., 2024). We hypothesized that (*i*) the relative contributions of genetic and environmental variation to pre-anthesis phase duration differ among developmental phases; (*ii*) the CP phase exhibits a distinct pattern of genetic and environmental variation compared with the other pre-anthesis phases, potentially involving a different set of associated genomic regions; and (*iii*) phyllochron is associated with variation in pre-anthesis developmental timing, although the strength of this relationship depends on the environment. Accordingly, we aimed to (*1*) quantify genetic and environmental variation in pre-anthesis phase duration and phyllochron, (*2*) estimate the genetic and environmental components of variation for each developmental phases, and (*3*) identify genomic regions associated with these traits through single- and multi-environment GWAS and assess the extent of overlap among phases. This approach examines whether the CP phase represents a genetically and environmentally distinct component of wheat phenology.

## 2. Materials and methods

### 2.1. Germplasm

A total of 182 Chilean bread wheat (*Triticum aestivum* L.) genotypes were evaluated, of which 136 (75%) were obtained from the INIA-Carillanca germplasm collection and 46 (25%) from Semillas Baer (Chile). The genotypes were previously classified as spring, facultative, or winter types by the providing institutions based on phenotypic expression.

### 2.2. Genotyping and growth habit classification

All the wheats were genotyped using the Illumina Infinium 7k Wheat SNP Array (Illumina, San Diego, CA, USA), which comprises 6,731 single nucleotide polymorphisms (SNPs). Leaf samples were collected from seedlings at the two-leaf stage (Z12; Zadoks et al., 1974), placed in tubes, and dried at 60 °C with open lids for 4-12 h. The dried samples were shipped to SGS Institut Fresenius GmbH, TraitGenetics Division (Gatersleben, Germany) for DNA extraction and genotyping.

In addition, NeoCrop Technologies analyzed four PCR-based marker sets targeting the vernalization (*VRN*), photoperiod response (*Ppd-A1* and *Ppd-D1*), and earliness per se (EPS: *Eps-D1*, also known as *ELF3-D1*) loci using DNA extracted from independent samples. Each marker was reported as the presence or absence (TRUE/FALSE) of each allele, and two winter and two spring reference cultivars were included as controls. Based on their allelic profiles at these loci, which are associated with vernalization requirements, photoperiod sensitivity, and flowering time, genotypes were reclassified as spring, facultative, or winter types. The results of these PCR-based assays were incorporated into the genotypic matrix as additional markers.

Quality control was performed using the R package statgenGWAS (Rossum et al., 2024). Monomorphic markers, SNPs with > 20% missing data, and SNPs with a minor allele frequency (MAF) < 5% were excluded. Duplicate SNPs were also removed, and missing genotypes were imputed with Beagle v5.2 (Browning et al., 2021, 2018) implemented within statgenGWAS. After filtering, 6,085 high-quality SNPs remained. For each trait-specific analysis, markers were re-filtered by MAF within the subset of genotypes with complete phenotypic data, yielding 174 genotypes and 5,684 SNPs for FC (Field Condition); 167 genotypes and 5,673 SNPs for CL (Cold Long) and WL (Warm Long); and 76 genotypes and 5,215 SNPs for CS (Cold Short) and WS (Warm Short). SNP positions were assigned according to the IWGSC RefSeq v2.1 reference genome (Zhu et al., 2021).

### 2.3. Experiments under controlled conditions

Photoperiod and vernalization sensitivity were evaluated in a speed breeding facility at the Institute of Plant Production and Protection, Universidad Austral de Chile (Valdivia, Los Ríos Region, Chile), using the four controlled-environment treatments described in Table 1.

**Table 1.** Controlled-environment treatments used to characterize photoperiod and vernalization sensitivity: sowing date, photoperiod, vernalization, and expected flowering-pathway state. Expected states were inferred from the literature (Brown et al., 2026), and gene expression was not measured in this study.

| **ID** | **Sowing date** | **Treatment description** |
|---|---|---|
| 1 | July 03, 2023 | *CL (Cold Long)*: expected to represent maximum expression of the flowering-promoting genes *Vrn1* and *Vrn3*, along with the complete repression of the flowering repressor *Vrn2*. |
| 2 | May 23, 2023 | *WL (Warm Long)*: expected to represent a condition in which *Vrn1* expression was not induced, while *Vrn2* remained highly expressed under long photoperiods, preventing the initial induction of *Vrn3*. |
| 3 | May 03, 2024 | *WS (Warm Short)*: expected to represent the absence of vernalization combined with a short photoperiod, preventing the activation of *Vrn1*, *Vrn2*, and *Vrn3*, which remained at their basal expression levels without transcriptional induction. |
| 4 | June 12, 2025 | *CS (Cold Short)*: expected to represent maximum *Vrn1* expression; however, the short photoperiod did not induce *Vrn3* expression and maintained *Vrn2* in a repressed state. |

L=Long day (16h); S=Short day (10h); C=Cold (vernalized); W=Warm (non-vernalized)

A 50% partially replicated row-column design (Williams et al., 2011) was used for each treatment, with half of the 182 genotypes allocated to two replicates and the remaining half to a single replicate. Two seeds of each genotype were sown per experimental unit in plastic seedling trays (55 × 55 mm upper opening, 20 × 20 mm base, and 110 mm depth) filled with Biobizz Light·Mix® growing substrate. Plants were irrigated uniformly throughout the experiment.

Each treatment was run once, between 2023 and 2025 (Table 1), so treatment effects are confounded with run. Photosynthetic photon flux density was the same under both photoperiods (650 µmol m⁻² s⁻¹), giving daily light integrals of ≈23 mol m⁻² d⁻¹ (10 h) and ≈37 mol m⁻² d⁻¹ (16 h). Each tray cell had a volume of ≈0.17 L.

#### 2.3.1. Temperature

Air temperature was maintained between approximately 20 and 22 °C across all controlled environments, which is within the optimum range for wheat development (Porter and Gawith, 1999; Watson et al., 2018). Air temperature was recorded every 30 min using six iButton® data loggers (Thermochron DS1922L) installed within each environment. These records were used to calculate the daily thermal time (growing degree days, °Cd).

#### 2.3.2. Photoperiod

The speed breeding facility was equipped with LED lighting (Apollo Evolution PRO), positioned 50 cm above the plant canopy, and provided an average photosynthetic photon flux density (PPFD) of 650 μmol m⁻² s⁻¹ over an effective area of 80 × 80 cm. The photoperiod treatments consisted of 16 h (long day) and 10 h (short day), following Slafer and Rawson (1995).

#### 2.3.3. Vernalization

After emergence, seedling trays were transferred from the speed-breeding facility to a cold room at the experimental station (Estación Experimental Agropecuaria Austral); 3.5 km from the Institute of Plant Production and Protection, Universidad Austral de Chile. Plants were exposed to a constant temperature of 3 ± 2 °C under a controlled photoperiod for eight weeks until the second leaf had fully elongated. The thermal time accumulated during vernalization was included in the total crop thermal time to ensure comparability between the vernalized and non-vernalized treatments. The vernalization temperature and duration were selected based on previous studies describing optimal conditions for wheat development and to meet vernalization requirements (Davidson et al., 1985; Porter and Gawith, 1999).

### 2.4. Field experiments

Field experiments were conducted during the 2024–2025 and 2025–2026 growing seasons at the Estación Experimental Agropecuaria Austral, Universidad Austral de Chile (39°47′ S, 73°14′ W). The panel comprised 182 genotypes. In the 2024-2025 season, 136 genotypes were sown on September 13, 2024, and the remaining 46 genotypes on September 25, 2024, once their seed became available. Because the second sowing included only these 46 late-arriving genotypes, both September sowings were combined into a single field environment for analysis (September 2024). In the 2025-2026 season, all 182 genotypes were evaluated under three independent sowing dates (May 20, July 3, and August 18). Within each sowing date, all entries were established on the same day. Thus, the panel was evaluated in four field environments (September 2024, May 2025, July 2025 and August 2025) (Table S1a).

The 2024 experiment was established as an unreplicated single-row trial, whereas the 2025 experiments followed a resolvable row-column design with two replicates. Experimental units consisted of 1 m rows spaced 0.30 m apart and sown at a target density of 50 seeds m⁻¹ (approximately 167 plants m⁻²). Basal fertilization was uniformly applied at rates of 250 kg N ha⁻¹, 800 kg P_2_O_5_ ha⁻¹, and 105 kg K_2_O ha⁻¹. Weather data were obtained from the on-site meteorological station at 30 min intervals throughout the experiments. These data were used to calculate the thermal time (°Cd).

### 2.5. Phenology assessment

Phenological development was assessed under both controlled environments (speed-breeding facility) and field conditions through regular observations of the main developmental stages. Phenological stages were recorded according to the Zadoks decimal scale (Zadoks et al., 1974), complemented by the criteria defined in the Single Culm Development Scale (SCDS) proposed by Celestina et al. (2023).

Under both environments, the calendar dates of emergence (Z10), stem elongation (Z31), flag leaf emergence (Z39), booting (Z45), and anthesis (Z65) were recorded. Emergence was considered to have occurred when the coleoptile emerged above the soil surface and was visible in at least 50% of the plants within each experimental unit. Stem elongation (Z31) was recorded when the first node of the main stem became detectable by palpation at the base of the plant. Flag leaf emergence (Z39) was defined as the stage when the ligule of the flag leaf was visible in at least 50% of the main stems. Booting (Z45) was recorded when the flag leaf sheath became swollen due to spike development prior to its emergence from the leaf sheath. Anthesis (Z65) was recorded when extruded anthers were visible in at least 50% of the spikelets of the main spike in 50% of the evaluated plants.

Leaf development was quantified using the Haun stage (HS) scale (Haun, 1973), which expresses the progressive number of fully expanded leaves as a continuous variable, providing a high-resolution description of leaf appearance during the vegetative stages. Under controlled environment conditions, the Haun stage was recorded individually for all 182 genotypes throughout the vegetative period. In the field, the Haun stage was recorded in a subset of 15 genotypes selected for photoperiod and vernalization sensitivities and to include spring, facultative, and winter habits, in the May, July, and August 2025 sowings (it was not recorded in September 2024). These observations were used exclusively for calculating the phyllochron.

Phenological assessments were conducted twice a week throughout most of the crop cycle. During periods of rapid phenological progression, particularly between stem elongation (Z31) and anthesis (Z65), the assessment frequency was increased to at least five observations per week to improve the accuracy of determining the date of occurrence of each developmental stage of the plant.

### 2.6. Phenological data processing

#### 2.6.1. Thermal time calculation

Daily thermal time (DTT, °Cd d⁻¹) was calculated separately for controlled environment and field experiments. Under controlled-environment conditions (speed breeding), DTT was estimated from the hourly mean temperature (HT), calculated as the arithmetic mean of 48 temperature records collected at 30 min intervals over a 24 h period using iButton® data loggers (Eq. 1).

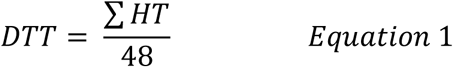

For the field experiments, DTT was estimated from the daily maximum (T_max_) and minimum (T_min_) air temperatures recorded by the meteorological station located at the Estación Experimental Agropecuaria Austral (Eq. 2).

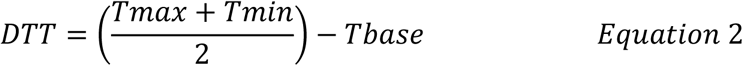

For both environments, a base temperature (T_base_) of 0 °C and an upper temperature threshold of 35 °C were adopted, following values commonly used for wheat development (Bloomfield et al., 2023; Porter and Gawith, 1999). Finally, the accumulated thermal time (ATT) was calculated as the cumulative sum of daily DTT values from emergence to the occurrence of each phenological stage evaluated (Eq. 3).

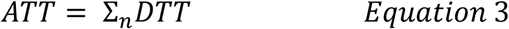

#### 2.6.2. P-spline modelling

The relationship between phenological development and accumulated thermal time (ATT, °Cd) was modelled using penalized splines (*P-splines*), a flexible approach that describes developmental progression as a continuous function and enables interpolation between successive phenological observations. The modelling procedure was applied to both controlled-environment and field experiments by fitting individual curves for each plant based on accumulated thermal time and the observed phenological stages. Analyses were performed using the *LMMsolver* package in R (Boer, 2023), which implements P-splines within a linear mixed-model framework.

Curves describing phenological development according to the Zadoks scale were fitted using observations from all the plants evaluated in both experimental environments. In contrast, curves based on the Haun scale were fitted only for plants in the subset of genotypes for which leaf development was recorded, comprising all genotypes under controlled environment conditions and a representative subset of 15 genotypes in the field experiments.

The fitted curves were then used to estimate the accumulated thermal time required from sowing (day 0) to reach both the vegetative stages defined by the Haun scale and the target developmental stages of the Zadoks scale, namely emergence (Z10), stem elongation (Z31), flag leaf emergence (Z39), booting (Z45), and anthesis (Z65). These estimates were obtained for each individual plant and were subsequently used to calculate the thermal duration of the developmental phases and the phyllochron, described in Sections 2.6.3 and 2.6.4.

#### 2.6.3. Calculation of adjusted means

To account for spatial variation within the experiments, the accumulated thermal time (ATT) estimates obtained from the P-spline models were spatially adjusted using the Spatial Analysis of Field Trials with Splines (SpATS) approach (Rodríguez-Álvarez et al., 2018). Spatial adjustment was performed independently for each experimental environment (CL, WL, CS, and WS, and May, July, and August field sowings).

Within each environment, the ATT estimates corresponding to the Haun developmental stages and target Zadoks stages (Z31, Z39, Z45, and Z65) were analyzed by fitting a separate model for each stage within each environment. The fitted models incorporated the experimental design and two-dimensional penalized spline surfaces to account for spatial heterogeneity across the experimental area.

The fitted models were used to obtain the best linear unbiased estimators (BLUEs) of accumulated thermal time for each genotype within each environment. These adjusted estimates were subsequently used to derive thermal duration traits and phyllochron.

Because the September 2024 field experiment was established as an unreplicated single-row trial, spatial adjustment was not applied to this environment. Consequently, the thermal durations and phyllochron for this experiment were calculated directly from the accumulated thermal time estimates obtained from the P-spline models.

#### 2.6.4. Calculation of derived phenological traits

The spatially adjusted ATT estimates (BLUEs) obtained from the SpATS models were used to derive the phenological traits analyzed in this study. These included three thermal duration traits describing pre-anthesis development and the phyllochron. The thermal duration traits were calculated as follows:

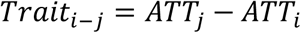

where (*ATT_i_*) and (*ATT_j_*) represent the accumulated thermal time (°Cd) at the initial and final phenological stages, respectively.

Three thermal duration traits were derived: (i) stem elongation to anthesis (Z31–Z65), representing the stem elongation phase; (ii) flag leaf emergence to anthesis (Z39–Z65), used here as an operational proxy of the critical period for grain number determination (Fischer et al., 2024); and (iii) booting to anthesis (Z45–Z65), representing the final phase before anthesis.

Phyllochron, defined as the thermal time between the appearance of successive leaf tips on the main steam (Baumont et al., 2019), was estimated independently for each genotype as the inverse of the slope of the linear regression between Haun stage (HS) and spatially adjusted accumulated thermal time (ATT) estimates (BLUEs):

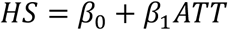

where (HS) is the observed Haun stage, (ATT) is the accumulated thermal time (°Cd), (*β*_0_) is the intercept, and (*β*_1_) is the leaf appearance rate (leaves °Cd⁻¹). The phyllochron was calculated as the reciprocal of the slope:

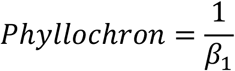

and expressed as accumulated thermal time per leaf (°Cd leaf⁻¹).

To ensure that the linear regression was fitted within the range of stable leaf appearance, the analysis was restricted to observations between Haun stages 3 and 7. This criterion was applied to all environments except the WL treatment, where the number of observations within this interval was insufficient for a robust model fitting. In this case, all the available observations were used.

### 2.7. Data analysis

#### 2.7.1. Multi-environment mixed-model analysis and heritability

Thermal duration traits and phyllochron were analyzed using linear mixed models fitted separately for the controlled environment and field datasets.

The following model was fitted to the data:

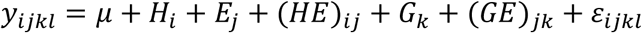

where (*y_ijkl_*) is the observed phenotypic value of the corresponding trait, (*μ*) is the overall mean, (*H_i_*) is the fixed effect of growth habit, (*E_j_*) is the fixed effect of environment, ((*HE*)*_ij_*) is the fixed interaction between growth habit and environment, (*G_k_*) is the random effect of genotype, ((*GE*)*_jk_*) is the random genotype-by-environment interaction, and (*ε_ijkl_*) is the residual error.

The growth habit, environment, and their interaction were treated as fixed effects because they represented predefined experimental factors of biological interest. Genotype and genotype-by-environment interaction were fitted as random effects to estimate the corresponding variance components. Variance components were estimated using restricted maximum likelihood (REML).

Genetic variance (σ*_G_*^2^), genotype-by-environment interaction variance (σ^2^*_G×E_*), and residual variance (*σ_e_*^2^) were extracted from fitted models. Best linear unbiased predictors (BLUPs) of genotypic effects were also obtained and used to characterize genotypic variations across environments.

Broad-sense heritability was estimated according to the Cullis method (Cullis et al., 2006):

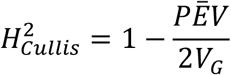

where *PĒV* is the average prediction error variance of the pairwise genotype differences, and *V_G_*is the estimated genetic variance component. Heritability was calculated separately for each thermal duration trait and phyllochron.

The significance of the fixed effects was assessed using F-tests with Satterthwaite’s approximation for the denominator degrees of freedom. Estimated marginal means (EMMs) were obtained for significant fixed effects and interactions and used for graphical representation and pairwise comparisons.

For controlled environment experiments, mixed-model analyses included all 182 genotypes. In field experiments, mixed-model analyses of thermal duration traits included the complete set of genotypes, whereas phyllochron was analyzed only for a subset of 15 representative genotypes for which Haun stage observations were available.

All statistical analyses were performed using R (R Core Team, 2026). Linear mixed models were fitted using the *lme4* (Bates et al., 2015) and *lmerTest* (Kuznetsova et al., 2017) packages. Variance components, best linear unbiased predictors (BLUPs), and Cullis broad-sense heritability estimates were obtained using the *sommer* package (Covarrubias-Pazaran, 2016). Estimated marginal means were calculated using *emmeans* (Lenth and Piaskowski, 2026). Data manipulation and graphical preparation were performed using the *tidyverse* collection of packages.

#### 2.7.2. Genome-wide association study

Genome-wide association study (GWAS) was performed using the best linear unbiased estimates (BLUEs) of thermal duration (°Cd) from Z31, Z39, and Z45 to anthesis (Z65), scaled to unit variance. The analysis covered the CL, WL, CS, and WS treatments in the controlled environment (CE) and the four field environments (FC). Single-environment association mapping was conducted with a linear mixed model (LMM) (Yu et al., 2006) implemented in the R package statgenGWAS, and multivariate and multi-environment analyses with the R package statgenQTLxT (Van Rossum and Kruijer, 2023). Population structure was accounted for using the genomic relationship matrix (kinship) computed according to Astle and Balding (2009), and estimated variance components using the restricted maximum likelihood (REML) algorithm (Kang et al., 2008). Multi-environment models were fitted with a factor-analytic covariance structure with two factors, separately for FC, CL/WL, and CS/WS. Model calibration was assessed using the genomic inflation factor (λ) and QQ plots.

Two significance thresholds were applied to the global test statistic (LOD). SNPs with −log10(p) ≥ 3 were considered suggestively significant, and SNPs exceeding the Bonferroni-corrected threshold, −log_10_(0.05/m), where m is the number of SNPs in each analysis, were considered significant. The common-effect and QTL×E terms were used to characterize the detected associations; reported with their nominal p-values, and p < 0.05 was considered significant for these terms without additional Bonferroni correction. This distinction is important because a SNP may exceed Bonferroni on the global test but not on the common-effect test, or vice versa. QTL plots were generated using statgenGWAS and statgenQTLxT, and Manhattan and QQ plots were generated using the R package CMplot (Yin et al., 2021).

#### 2.7.3. Relationships among phenological traits

To assess whether differences in pre-anthesis developmental timing are associated with variation in phyllochron, the relationships between thermal duration traits and phyllochron were evaluated using simple linear regression. Separate models were fitted for each environment, with thermal duration as the response variable and phyllochron as the explanatory variable. The analyses were conducted independently for stem elongation to anthesis (Z31–Z65), flag leaf emergence to anthesis (Z39–Z65), and the relative duration of the critical period, calculated as the ratio of Z39–Z65 to Z31–Z65.

The following model was fitted to the data:

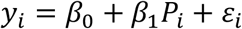

where *y_i_* is the phenological trait of interest, *P_i_* is the phyllochron, *β*_0_ is the intercept, *β*_1_ is the regression coefficient describing the change in the trait per unit increase in phyllochron, and *ε_i_* is the residual error, assumed to follow a normal distribution with mean zero and constant variance.

For each regression model, the regression coefficient (*β*_1_), coefficient of determination (*R*^2^), and significance of the regression slope (*P*-value) were obtained to quantify the strength and direction of the association between traits. Regression analyses were performed independently for each environment using the stats package in R, whereas graphical representations were generated using ggplot2.

## 3. Results

### 3.1. Phenology groups created from molecular data

Among the spring-type genotypes recorded in the passport data, 76 (79.2%) were consistent with the molecular reclassification based on the *Vrn-1*, *Ppd-1*, and *Eps* genes, whereas 17 were reclassified as facultative and three as winter types. After reclassification, genotypes with unknown growth habits were distributed across three categories: spring (n = 7), facultative (n = 7), and winter (n = 5) growth habits. Among the facultative genotypes, 16 (61.5%) retained their original classification, whereas six were reclassified as winter and four as spring types. Similarly, among the winter genotypes, 35 (85.4%) matched passport records, while four were reclassified as facultative and two as spring-type. Considering only genotypes with a previously defined growth habit in the passport data (n = 163), the overall concordance between the two classification systems reached 77.9% (n = 127).

### 3.2. Duration of the development stages

Thermal time duration varied across growth habits and environments (Table 2). Within the controlled environment (CE), the Z31–anthesis phase was longest average in winter (821 ± 547 °Cd), followed by facultative (665 ± 394 °Cd) and spring (423 ± 147 °Cd) genotypes. In contrast, the duration of the critical period (Z39–anthesis) was much more conserved among habits; facultative (267 ± 52 °Cd), winter (265 ± 36 °Cd) and spring (239 ± 35 °Cd). As was that of Z45–anthesis; spring (170 ± 15 °Cd), facultative (167 ± 29 °Cd) and winter (162 ± 18 °Cd). A similar pattern was observed in the field (FC), the Z31–anthesis averaged was longest in winter (579 ± 174 °Cd), followed by facultative (546 ± 182 °Cd) and spring (454 ± 155 °Cd). For the Z39–anthesis (critical period), the order was spring (235 ± 44 °Cd), facultative (227 ± 28 °Cd), and winter (226 ± 25 °Cd), and for Z45–anthesis it was spring (165 ± 35 °Cd), winter (151 ± 14 °Cd), and facultative (148 ± 17 °Cd).

**Table 2.** Thermal time duration (°Cd) from Zadoks 31, Z39 (flag leaf), and Z45 (Booting) to anthesis (Z65) for facultative, spring, and winter genotypes in four controlled-environment treatments (CL, CS, WL, WS) and four field environments (May, Jul, Aug, Sep). Values are means ± SD across genotypes within each environment; n indicates the number of genotypes.

| **Env** | **Growth habit** | **n** | **Zadoks 31 – Anthesis (°Cd)** |  |  |  | **Flag leaf – Anthesis (°Cd)** |  |  |  | **Booting – Anthesis (°Cd)** |  |  |  |
|  |  |  | **Mean** | **SD** | **Min** | **Max** | **Mean** | **SD** | **Min** | **Max** | **Mean** | **SD** | **Min** | **Max** |
|---|---|---|---|---|---|---|---|---|---|---|---|---|---|---|
| *Controlled environment* |  |  |  |  |  |  |  |  |  |  |  |  |  |  |
| CL | Facultative | 44 | 324.29 | 91.37 | 192 | 638 | 219.98 | 88.14 | 95 | 578 | 171.68 | 84.35 | 64 | 503 |
| CL | Spring | 89 | 299.06 | 78.57 | 215 | 788 | 211.37 | 64.14 | 122 | 535 | 163.87 | 62.50 | 79 | 465 |
| CL | Winter | 49 | 347.72 | 83.32 | 243 | 585 | 228.93 | 80.21 | 133 | 475 | 170.04 | 79.35 | 81 | 435 |
| CS | Facultative | 41 | 1104.98 | 515.68 | 396 | 1867 | 340.24 | 108.84 | 231 | 600 | 173.44 | 45.07 | 102 | 238 |
| CS | Spring | 85 | 579.35 | 380.00 | 251 | 1814 | 289.27 | 164.45 | 172 | 1124 | 171.93 | 67.64 | 95 | 458 |
| CS | Winter | 45 | 1049.15 | 484.62 | 478 | 1712 | 315.01 | 169.14 | 155 | 841 | 150.38 | 84.88 | 81 | 436 |
| WL | Facultative | 44 | 339.83 | 97.80 | 218 | 646 | 248.73 | 62.90 | 170 | 492 | 195.29 | 53.60 | 110 | 407 |
| WL | Spring | 88 | 295.22 | 57.50 | 140 | 464 | 228.73 | 51.12 | 111 | 378 | 189.77 | 50.96 | 92 | 341 |
| WL | Winter | 39 | 401.02 | 211.36 | 158 | 1371 | 259.76 | 92.60 | 121 | 582 | 184.18 | 73.95 | 89 | 429 |
| WS | Facultative | 44 | 891.45 | 439.02 | 428 | 1844 | 259.84 | 91.29 | 189 | 491 | 126.01 | 37.32 | 53 | 185 |
| WS | Spring | 88 | 517.08 | 260.81 | 276 | 1543 | 225.05 | 26.24 | 162 | 309 | 154.19 | 29.35 | 71 | 220 |
| WS | Winter | 49 | 1487.52 | 554.64 | 534 | 2032 | 257.37 | 49.16 | 196 | 317 | 145.07 | 57.73 | 79 | 221 |
| *Field condition* |  |  |  |  |  |  |  |  |  |  |  |  |  |  |
| May | Facultative | 44 | 800.66 | 105.03 | 575 | 964 | 249.36 | 36.89 | 185 | 352 | 160.30 | 27.67 | 104 | 229 |
| May | Spring | 89 | 649.85 | 80.63 | 493 | 886 | 292.47 | 48.90 | 192 | 533 | 207.39 | 42.76 | 117 | 379 |
| May | Winter | 48 | 829.12 | 111.80 | 524 | 1003 | 252.26 | 34.30 | 207 | 374 | 164.38 | 33.95 | 109 | 314 |
| Jul | Facultative | 44 | 552.14 | 82.44 | 387 | 755 | 214.13 | 26.18 | 136 | 266 | 139.74 | 19.71 | 98 | 203 |
| Jul | Spring | 89 | 508.02 | 70.20 | 344 | 674 | 225.41 | 29.59 | 172 | 354 | 158.98 | 28.80 | 103 | 256 |
| Jul | Winter | 48 | 560.31 | 106.54 | 427 | 792 | 215.33 | 30.11 | 127 | 263 | 139.91 | 17.90 | 95 | 188 |
| Aug | Facultative | 44 | 406.99 | 78.21 | 259 | 560 | 193.07 | 30.28 | 117 | 269 | 128.44 | 22.88 | 87 | 212 |
| Aug | Spring | 89 | 329.26 | 40.66 | 223 | 442 | 185.19 | 27.00 | 122 | 271 | 122.32 | 17.63 | 75 | 165 |
| Aug | Winter | 48 | 481.89 | 102.58 | 277 | 712 | 196.01 | 25.76 | 136 | 259 | 138.48 | 18.36 | 105 | 168 |
| Sep | Facultative | 44 | 423.66 | 48.89 | 329 | 590 | 250.15 | 58.25 | 187 | 509 | 162.67 | 56.04 | 107 | 451 |
| Sep | Spring | 89 | 329.66 | 48.34 | 213 | 454 | 237.58 | 21.20 | 185 | 289 | 170.05 | 21.28 | 103 | 216 |
| Sep | Winter | 45 | 443.60 | 220.65 | 115 | 1105 | 238.45 | 56.73 | 115 | 325 | 160.58 | 39.64 | 78 | 280 |

CL=Cold Long; CS=Cold Short; WL=Warm Long; WS=Warm Short; SD=Standard Deviation; °Cd=Degree days; Env=Environment

Within each habit group, genotypic variation was substantial: across all environments, individual genotypes ranged from 192 to 1867 °Cd (facultative), 140 to 1814 °Cd (spring), and 115 to 2032 °Cd (winter) for Z31–anthesis; from 95 to 600 (facultative), 111 to 1124 (spring), and 115 to 841 °Cd (winter) for Z39–anthesis; and from 53 to 503 (facultative), 71 to 465 (spring), and 78 to 436 °Cd (winter) for Z45–anthesis. Therefore, mean durations differed among habit groups, particularly for Z31–anthesis (winter > facultative > spring, most clearly under CE), and genotypic ranges overlapped extensively among groups.

The largest environmental differences were observed in the Z31-to-anthesis phase. Under controlled conditions, short photoperiod treatments extended duration in winter (WS: 1488 °Cd) and facultative (CS: 1105 °Cd) genotypes, whereas spring genotypes reached 517 °Cd under WS and 579 °Cd under CS. Under field conditions, mean duration from Z31 to anthesis declined from 650–829 °Cd in the May sowing to 329–482 °Cd in August. The critical period (Z39-anthesis) averaged 211–340 °Cd under controlled conditions; in the field, this range decreased from 249–292 °Cd in May to 185–196 °Cd in August. In the May sowing, the mean Z39–Z65 phase was longest in spring genotypes (292 °Cd), followed by winter (252 °Cd) and facultative (249 °Cd) types (maximum individual values, 533, 374 and 352 °Cd, respectively). Under CS, spring genotypes had the shortest mean duration (289 °Cd, vs 315 °Cd in winter and 340 °Cd in facultative types), although individual spring genotypes reached up to 1124 °Cd. Finally, mean Z45–Z65 durations ranged from 126 to 195 °Cd among habit × treatment combinations under controlled conditions (maximum individual values, 185–503 °Cd); under field conditions, mean duration declined from 160–207 °Cd in May to 122–138 °Cd in August.

### 3.3. Pre-anthesis developmental phases

Under controlled-environment conditions, the thermal duration from Zadoks 31 to anthesis varied according to growth habit, treatment, and their interaction (F = 10.05, P < 0.001; F = 121.64, P < 0.001; and F = 24.12, P < 0.001, respectively), with the treatment effect being an order of magnitude larger than that of growth habit. Durations were longest under the short-photoperiod treatments (CS and WS) and it was precisely in these treatments that growth-habit differences were detected (Figure 2, panel a). In WS, the three growth habits differed significantly, with winter genotypes showing the longest duration; in CS, winter and facultative genotypes exhibited longer durations than spring genotypes. In contrast, no habit differences were detected under CL or WL, where durations were shortest.

**Figure 1.**
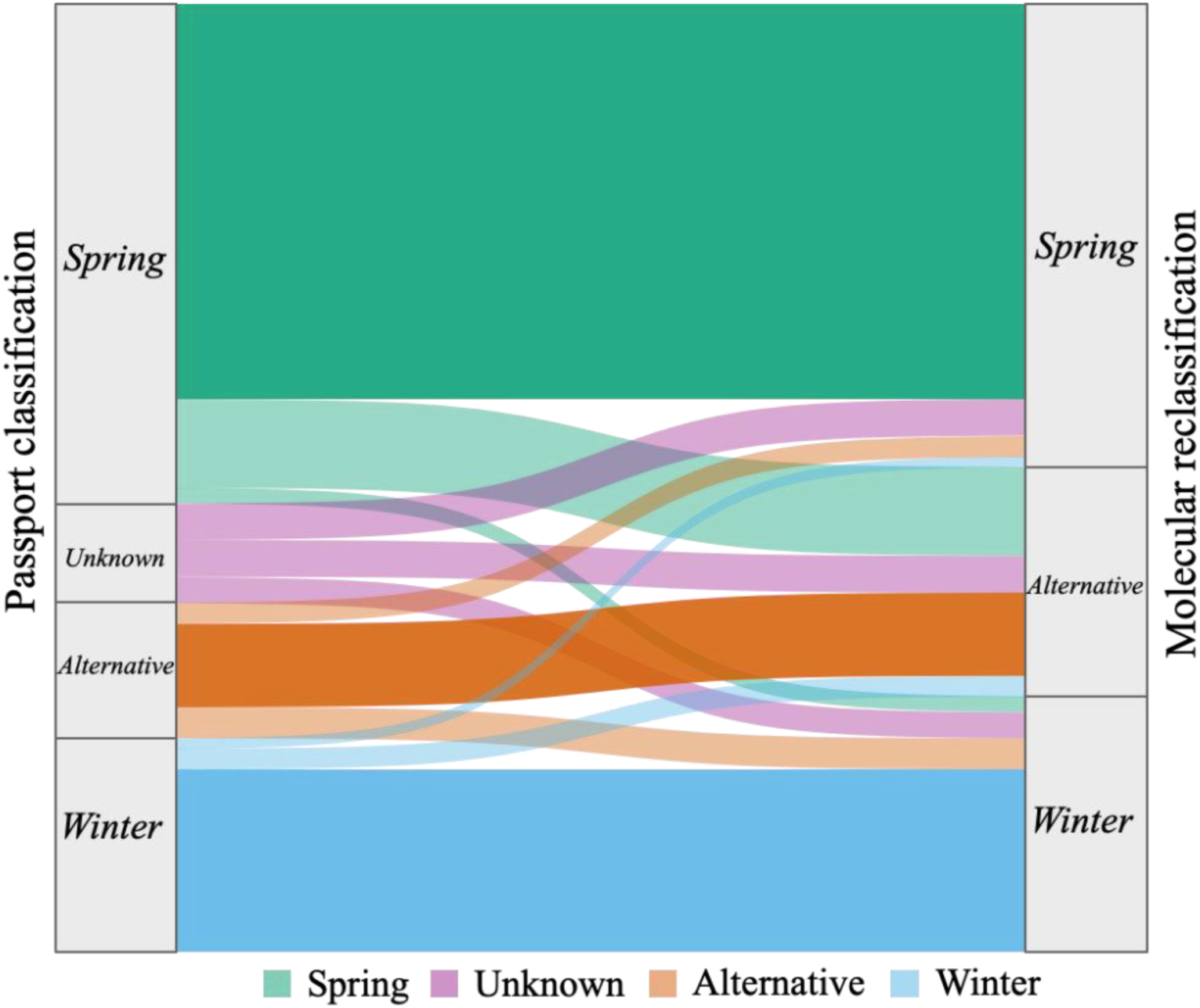
Reclassification of growth habit of 182 bread wheat genotypes based on PCR-based markers for the *VRN*, *Ppd-A1*, *Ppd-D1*, and *EPS* loci.

**Figure 2.**
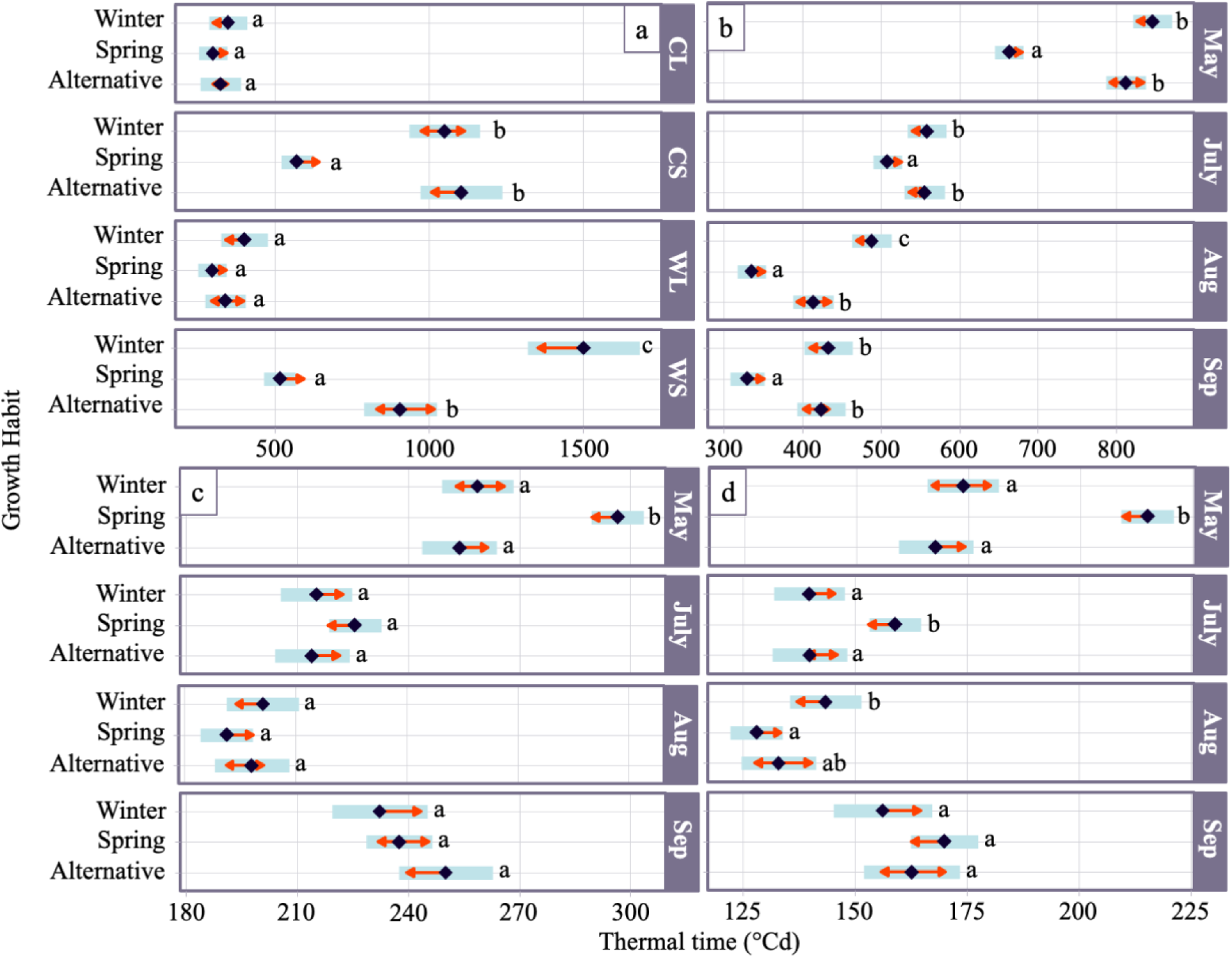
Estimated marginal means (EMMs) of thermal time duration (°Cd) obtained from the mixed model for the significant habit × environment interaction for different developmental phases evaluated under controlled and field conditions. Panels show (a) Zadoks 31 to anthesis under controlled conditions (CL, CS, WL, and WS) and under field conditions for (b) Zadoks 31 to anthesis, (c) flag leaf emergence to anthesis, and (d) booting to anthesis across sowing dates (May, July, August, and September). Dark blue diamonds indicate estimated marginal means (EMMs), light-blue horizontal bars represent 95% confidence intervals, and red comparison arrows illustrate pairwise differences among means based on Tukey-adjusted comparisons. Means sharing the same letter are not significantly different (P < 0.05).

The thermal duration from flag leaf emergence (Zadoks 39) to anthesis was associated exclusively with treatment (F = 20.73, P < 0.001), while neither growth habit nor the interaction term was significant (P > 0.05). Among treatments, durations were longest in CS (315 °Cd), followed by WL (247 °Cd), whereas CL showed the shortest duration (219 °Cd); WS was intermediate and did not differ from either CL or WL. A similar pattern was observed for booting (Zadoks 45) to anthesis, only the treatment effect was significant (F = 12.64, P < 0.001). In this phase, durations were greatest in WL (190 °Cd), followed by CS (169 °Cd) and CL (167 °Cd), and shortest in WS (147 °Cd); WL differed significantly from CL and WS, whereas CS showed intermediate values.

In the field experiment, thermal duration from Zadoks 31 to anthesis differed by growth habit, sowing date, and their interaction (F = 68.79, P < 0.001; F = 1032.40, P < 0.001; and F = 14.02, P < 0.001, respectively). The pattern varied by sowing date, with winter and facultative genotypes consistently showing longer durations than spring genotypes in May, July, and September, whereas all three growth habits differed in August. By contrast, the critical period (Z39-Z65) showed differences among growth habits only in the May sowing, despite significant effects of growth habit, sowing date, and their interaction (F = 7.32, P < 0.001; F = 204.42, P < 0.001; and F = 10.82, P < 0.001, respectively). In this sowing date, spring genotypes reached the longest duration (297 °Cd), while winter and facultative genotypes showed similar values (259 and 254 °Cd, respectively). From booting (Zadoks 45) to anthesis, growth habit, sowing date, and their interaction were also significant (F = 19.19, P < 0.001; F = 181.19, P < 0.001; and F = 18.64, P < 0.001, respectively). Differences among growth habits were detected in May, July, and August, but not in September. Spring genotypes exhibited the greatest duration in May (215 °Cd) and July (159 °Cd), whereas winter genotypes showed the highest value in August (144 °Cd), with facultative genotypes remaining intermediate.

The previous comparisons illustrate the sensitivity of each growth habit to environmental conditions across all sowings. However, from an agronomic perspective, each group should be evaluated under its optimal sowing window (Figure 2b-d). Under these windows, the three growth habits differed markedly in thermal duration from Z31 to Z65 and, to a lesser extent, in the duration of the critical period (Z39-Z65). Winter genotypes sown in May had the longest Z31-Z65 duration (846 °Cd) and a critical period of 259 °Cd. Spring genotypes sown in August had a much shorter Z31-Z65 duration (335 °Cd) and a more compressed critical period (191 °Cd). Facultative genotypes, adapted to both windows, differed greatly in Z31-Z65 duration between May (812 °Cd) and September (424 °Cd), but maintained a nearly constant critical period (254 and 250 °Cd, respectively).

This divergence persisted in the final phase, from booting to anthesis (Z45-Z65). Winter genotypes sown in May showed the longest Z45-Z65 duration (174 °Cd), spring genotypes sown in August the shortest (128 °Cd), and facultative genotypes were intermediate (168 °Cd in May and 163 °Cd in September). Thus, under their optimal sowing windows, winter and facultative genotypes had a critical period 59-68 °Cd longer than spring genotypes. The ranking among habits was the same for Z45-Z65 as for the critical period, even in this shorter developmental window.

### 3.4. Contrasting genetic control of developmental phases

Variance partitioning revealed contrasting patterns among the developmental phases (Table 3). The thermal duration from stem elongation to anthesis (Z31–Z65) showed the largest genotype-by-environment (G×E) contribution, particularly under controlled conditions, where G×E accounted for 74.5% of the total variance, while genetic variance represented only 5.8%. Under field conditions, G×E contributed less (13.5%), while residual variance accounted for 58.6% of the total variance. Heritability estimates for these phases were 0.16 and 0.69 under controlled and field conditions, respectively.

**Table 3.**
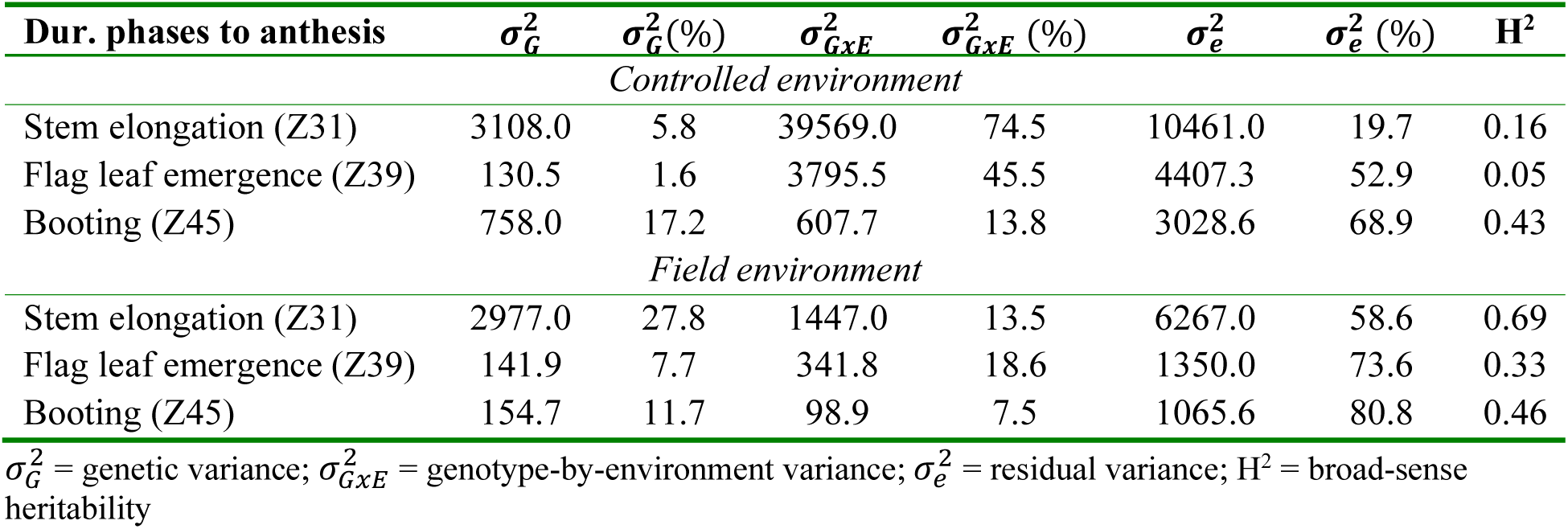
Estimated variance components (σ*_G_*^2^, σ^2^*_GXE_*, and σ*_e_*^2^) and their proportional contribution (%) to thermal time duration from stem elongation (Z31), flag leaf emergence (Z39), and booting (Z45) to anthesis under controlled and field environments.

| **Dur. phases to anthesis** | ***σ<sup>2</sup><sub>G</sub>*** | ***σ<sup>2</sup><sub>G</sub>***(%) | ***σ<sup>2</sup><sub>GxE</sub>*** | ***σ<sup>2</sup><sub>GxE</sub>*** (%) | ***σ<sup>2</sup><sub>e</sub>*** | ***σ<sup>2</sup><sub>e</sub>*** (%) | **H<sup>2</sup>** |
|---|---|---|---|---|---|---|---|
| *Controlled environment* |  |  |  |  |  |  |  |
| Stem elongation (Z31) | 3108.0 | 5.8 | 39569.0 | 74.5 | 10461.0 | 19.7 | 0.16 |
| Flag leaf emergence (Z39) | 130.5 | 1.6 | 3795.5 | 45.5 | 4407.3 | 52.9 | 0.05 |
| Booting (Z45) | 758.0 | 17.2 | 607.7 | 13.8 | 3028.6 | 68.9 | 0.43 |
| *Field environment* |  |  |  |  |  |  |  |
| Stem elongation (Z31) | 2977.0 | 27.8 | 1447.0 | 13.5 | 6267.0 | 58.6 | 0.69 |
| Flag leaf emergence (Z39) | 141.9 | 7.7 | 341.8 | 18.6 | 1350.0 | 73.6 | 0.33 |
| Booting (Z45) | 154.7 | 11.7 | 98.9 | 7.5 | 1065.6 | 80.8 | 0.46 |

*σ<sup>2</sup><sub>G</sub>* = genetic variance; *σ<sup>2</sup><sub>GxE</sub>* = genotype-by-environment variance; *σ<sup>2</sup><sub>e</sub>* = residual variance; H<sup>2</sup> = broad-sense heritability

Despite the relevance of the critical period, the Z39–Z65 phase was largely dominated by residual variance, which represented 52.9% and 73.6% of the total variance under controlled and field conditions, respectively. Consequently, genetic variance contributed only a small proportion of the observed variation, and this phase exhibited the lowest heritability estimates among all developmental phases (H² = 0.05–0.33). In contrast, the duration from booting to anthesis (Z45–Z65) exhibited a much stronger genetic signal and smaller G×E effects than the Z31–Z65 phase. For this phase, genetic variance accounted for 17.2% and 11.7% of the total variance under controlled and field conditions, respectively, whereas G×E contributed only 13.8% and 7.5%. As a result, heritability estimates for the Z45–Z65 phase were notably higher and remained highly stable across environments, ranging from 0.43 to 0.46.

### 3.5. Genotypic and environmental variation in phyllochron

The relative contribution of variance components varied substantially between environments (Table 4). In the controlled traits, residual variance largely explained phenotypic variation, whereas genetic and genotype-by-trait effects accounted for only a small proportion of the total variance. Conversely, in the field environment, genetic effects became the major source of variation, with genotype-by-environment interaction contributing (Table 4). This shift in variance structure was associated with a higher Cullis broad-sense heritability in the field (0.66) than in the controlled environment (0.34).

**Table 4.** Variance components of phyllochron calculated by mixed models fitted separately for controlled and field environments. Percentages represent the proportion of the total phenotypic variance explained by each variance component. Broad-sense heritability (H^2^) was estimated using the Cullis method.

| **Variance component** | **Controlled environment** | **% Total variance** | **Field environment** | **% Total variance** |
|---|---|---|---|---|
| *σ*<sub>*G*</sub><sup>2</sup> | 87.51 | 8.32 | 193.30 | 44.01 |
| *σ*<sub>*GxE*</sub><sup>2</sup> | 69.09 | 6.57 | 111.30 | 25.34 |
| *σ*<sub>*e*</sub><sup>2</sup> | 895.43 | 85.11 | 134.60 | 30.65 |
| *H*<sup>2</sup> | 0.34 | - | 0.66 | - |

*σ*<sub>*G*</sub><sup>2</sup> = genetic variance; *σ*<sub>*GxE*</sub><sup>2</sup> = genotype-by-environment variance; *σ*<sub>*e*</sub><sup>2</sup> = residual variance; H<sup>2</sup> = broad-sense heritability. Field estimates are based on 15 genotypes selected to photoperiod and vernalization sensitivities and are not directly comparable with controlled-environment estimates.

Under controlled conditions, phyllochron was significantly affected by growth habit (F = 24.74, P < 0.001), environment (F = 211.77, P < 0.001), and habit × environment interaction (F = 5.44, P < 0.001; Figure 3). Within CL, spring genotypes exhibited the lowest phyllochron (82.4 °Cd leaf^-1^), winter genotypes the highest (95.2 °Cd leaf^-1^), and facultative genotypes showed intermediate values. In CS, phyllochron increased from spring (134.9 °Cd leaf^-1^) to winter (152.3 °Cd leaf^-1^) and facultative (163.2 °Cd leaf^-1^) habits, with the latter two not differing significantly. In WL, spring and facultative genotypes showed similar phyllochron values (116.6 and 117.5 °Cd leaf^-1^, respectively), whereas winter genotypes exhibited higher values (146.8 °Cd leaf^-1^). In WS, spring genotypes had the lowest phyllochron (137.3 °Cd leaf^-1^), whereas facultative and winter genotypes showed higher, statistically similar values (152.7 and 157.0 °Cd leaf^-1^, respectively; Figure 3).

**Figure 3.**
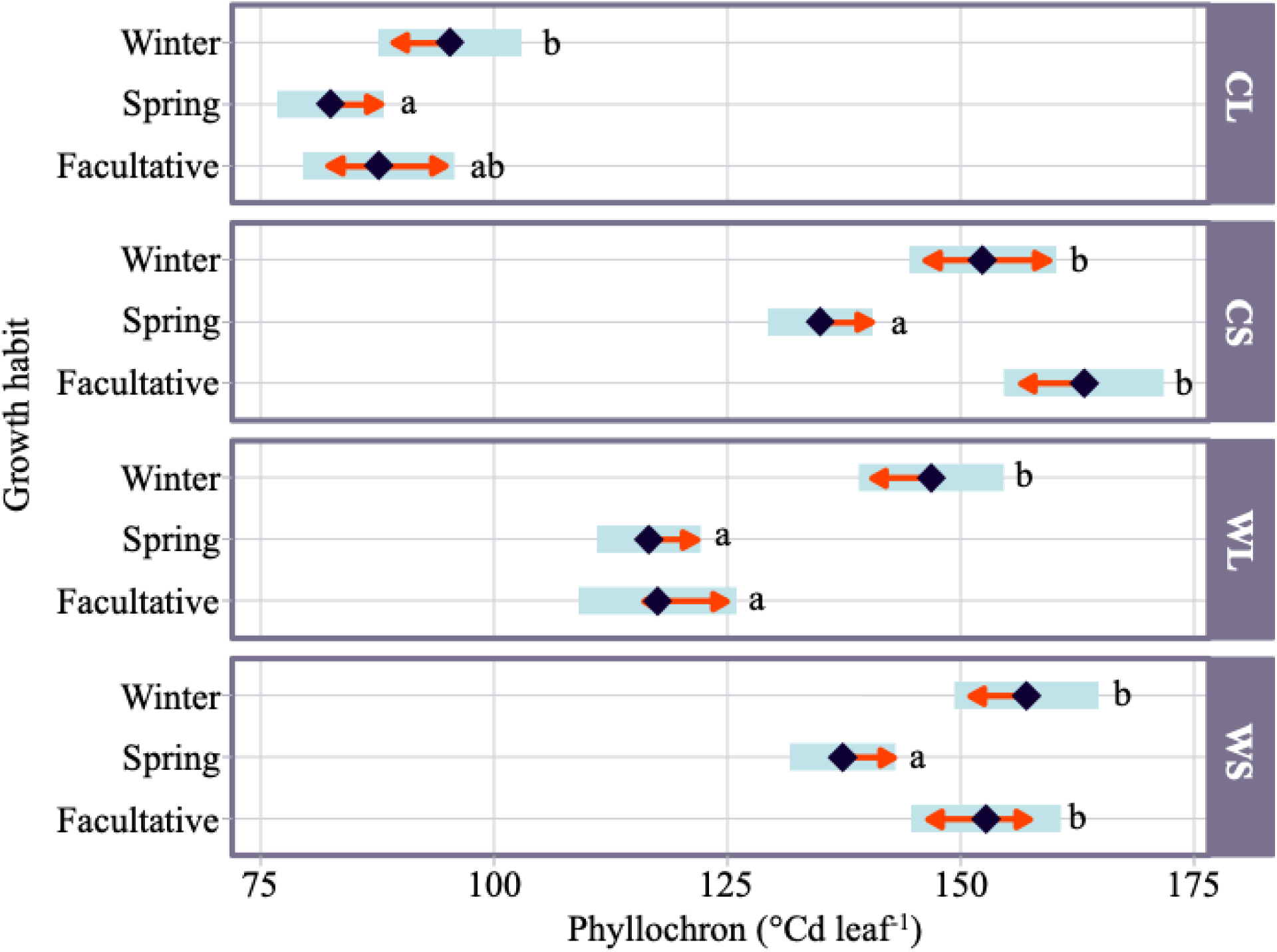
Estimated marginal means (EMMs) of phyllochron (°Cd leaf⁻¹) obtained from the mixed model for the habit × environment interaction under controlled-environment conditions. Dark-blue diamonds indicate EMMs, light-blue horizontal bars represent 95% confidence intervals, and red comparison arrows depict Tukey-adjusted pairwise comparisons among means. Non-overlapping comparison arrows indicate significant differences at P < 0.05. Means sharing the same letter are not significantly different according to Tukey’s test (P < 0.05).

Under field conditions, phyllochron was affected only by the environment (F = 3.70, P = 0.040), whereas neither growth habit (F = 0.56, P = 0.585) nor the habit × environment interaction (F = 0.15, P = 0.963) was significant. Across sowing environments, phyllochron ranged from 93.6 °Cd leaf⁻¹ in May to 80.1 °Cd leaf⁻¹ in August, while July showed an intermediate value of 89.1 °Cd leaf⁻¹. Pairwise comparisons indicated that phyllochron was greater in May than in August, whereas July did not differ significantly from either environment.

### 3.6. GWAS for developmental phase duration under controlled environments

Under controlled environments, GWAS identified nine suggestive associations in the CL/WL subset (167 genotypes) and 24 in the CS/WS subset (76 genotypes) (Table S3; Figure 4). In CL/WL, only one association on chromosome 3D exceeded the Bonferroni threshold. In CS/WS, no individual SNP exceeded this threshold, but a region on chromosome 3A (640.6–644.9 Mb) was highly significant in the common-effect test. The strongest signals from both analyses, the 3D locus in CL/WL and the 3A region in CS/WS, overlapped with associations detected under field conditions, as did a region on chromosome 2B.

**Figure 4.**
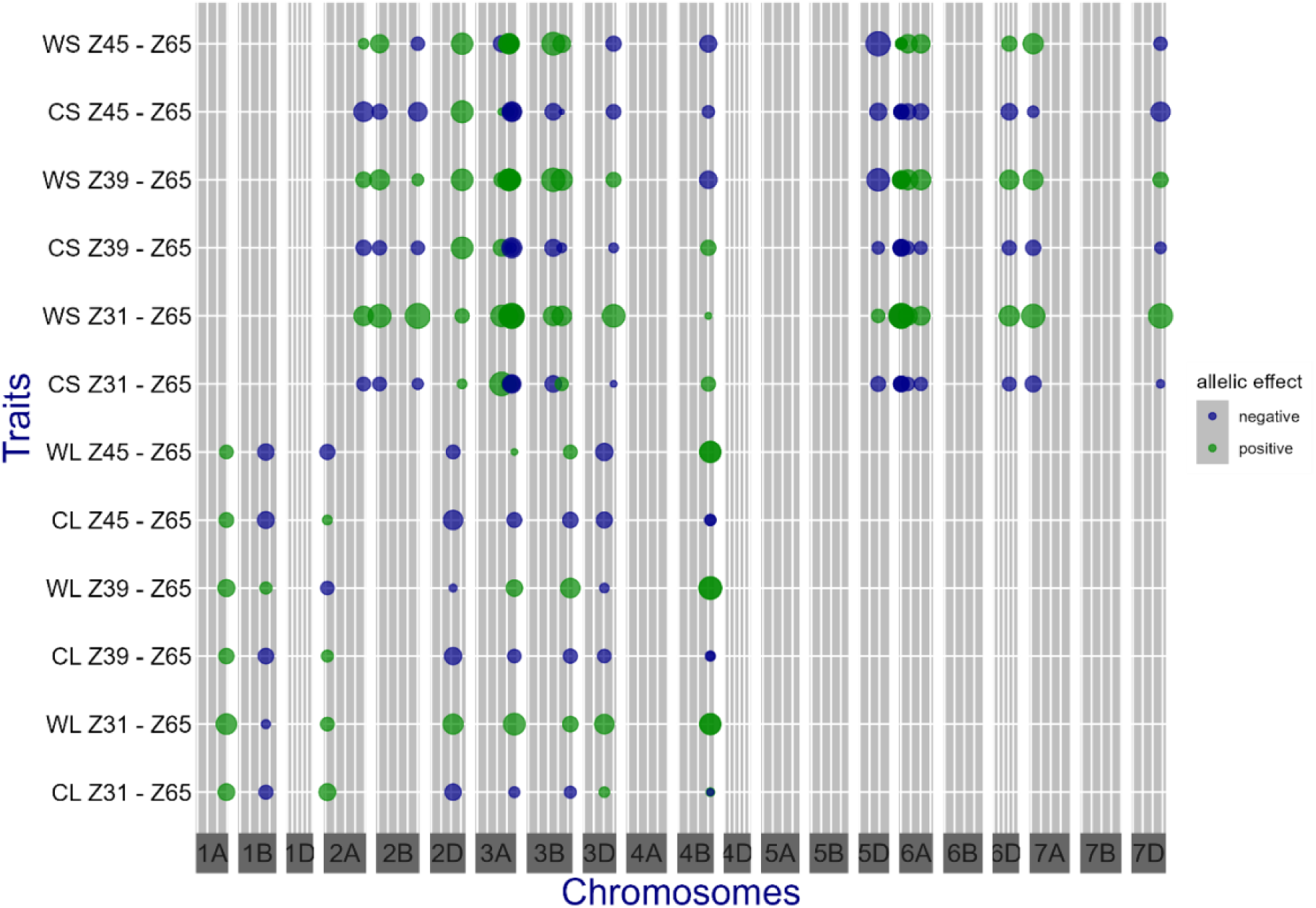
QTL plot of the thermal time duration from Z31, Z39, and Z45 to anthesis (Z65) under controlled environment (CE) treatments. The y-axis represents the evaluated combinations of temperature and photoperiod treatment with each developmental phase: long day (CL, WL) and short day (CS, WS). C = cold (vernalized), W = warm (non-vernalized), L = long day (16 h), S = short day (10 h). Each circle represents an SNP with −log10 p ≥ 3, positioned along the 21 chromosomes (1A–7D). Colored circles indicate the direction of the allelic effect (green, positive; blue, negative), and circle size indicates the normalized magnitude of the allelic effect.

Associations in CL/WL were distributed across the A, B, and D subgenomes, whereas those in CS/WS were more concentrated, particularly on chromosomes 3A and 6A. Significant QTL × E interactions were prevalent, affecting all SNPs in CL/WL and most (21 of 24) in CS/WS, which indicates that the genetic control of these phases is strongly environment-dependent.

Allelic effects differed among phases and environments. For the Z31–Z65 phase, alleles increased thermal duration in WS across all identified regions, whereas in CS most alleles had negative effects. For the critical period (Z39–Z65) and the Z45–Z65 phase, allelic effects were generally smaller and predominantly positive in WS. Some loci showed contrasting pleiotropic effects: the locus on chromosome 3D (412.2 Mb) increased Z31–Z65 duration but decreased both Z39–Z65 and Z45–Z65. In addition, several loci (e.g., on chromosomes 2D, 3A, and 3B) shifted from negative effects in CL to positive effects in WL. These associations were detected in genotypes that completed development to anthesis under restrictive conditions and should therefore be interpreted within this subset of the panel.

### 3.7. GWAS for developmental phase duration under field conditions

Under field conditions, GWAS identified 18 suggestive SNP associations for the duration of Z31–Z65, Z39–Z65, and Z45–Z65 across 11 wheat chromosomes (Table S1; Figure 5). The strongest association, on chromosome 1B, was the only single SNP exceeding the Bonferroni threshold. However, the common-effect test, revealed two additional significant SNPs, on chromosomes 1B and 3A. These field associations overlapped with those detected under controlled conditions on chromosomes 3D, 3A, and 2B.

**Figure 5.**
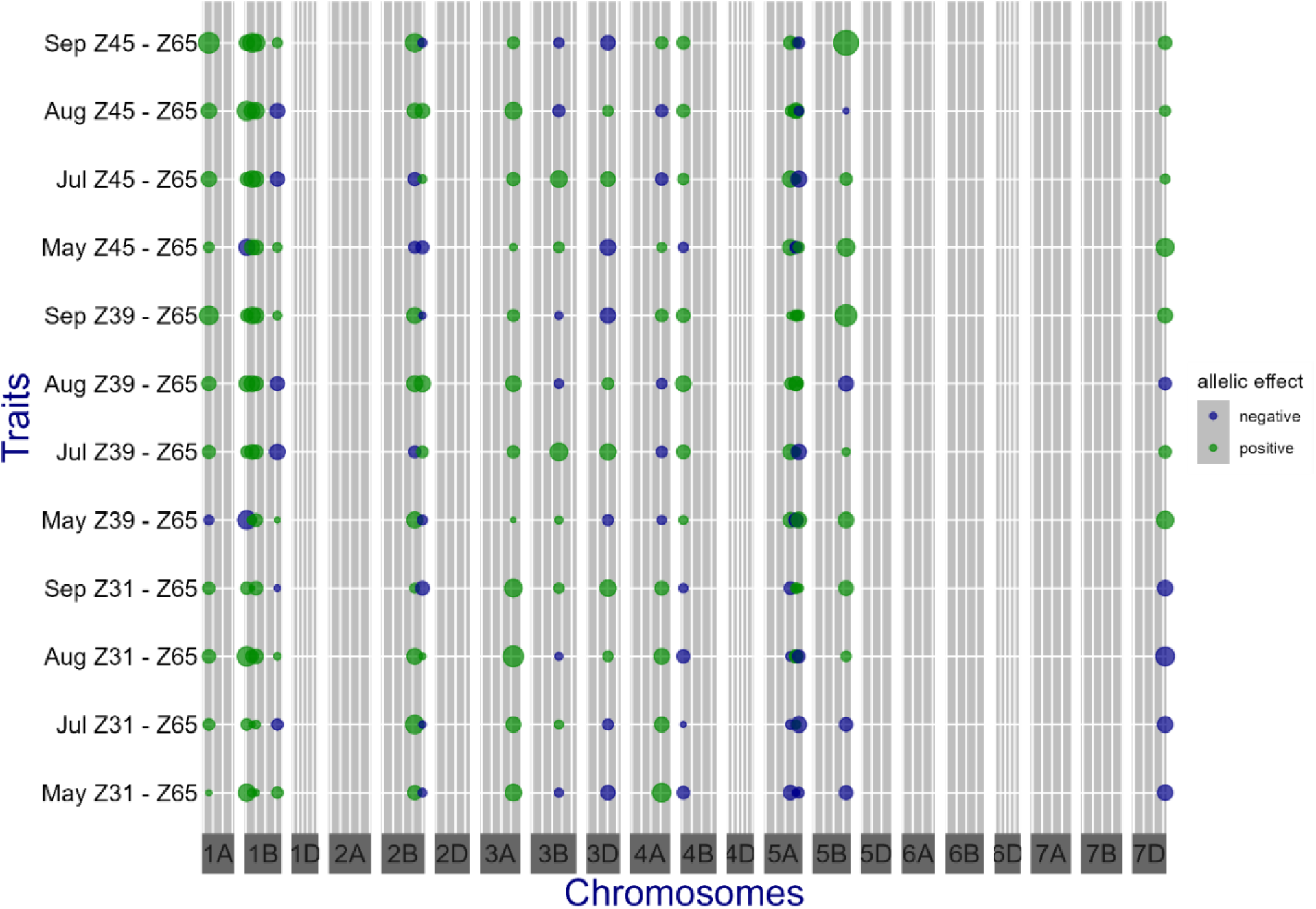
QTL plot of the thermal time duration from stem elongation (Z31), flag leaf emergence (Z39), and booting (Z45) to anthesis (Z65) under field conditions (FC). The analysis includes four field environments: May, July, and August 2025, and September 2024. The y-axis represents the evaluated combinations of each field environment with the developmental phases (Z31–Z65, Z39–Z65, and Z45–Z65). Each circle represents an SNP with −log10(p) ≥ 3, positioned along the 21 chromosomes (1A–7D). Colored circles indicate the direction of the allelic effect (green, positive; blue, negative), and circle size indicates the normalized magnitude of the allelic effect.

QTL×E interactions were prevalent, affecting 16 of the 18 SNPs (Table S2). Allelic effects often changed in sign and magnitude depending on sowing date and developmental phase. For instance, loci on chromosomes 4A and 4B had opposite effects on Z31–Z65 compared with Z39–Z65 and Z45–Z65. The main locus on chromosome 1B also had contrasting effects across sowing dates, increasing or decreasing phase durations depending on the environment.

In contrast, the association on chromosome 3A had a stable common effect across all sowing dates and phases, with no significant QTL×E interaction (Table S2). Its effect was positive in all environments, indicating that this locus has a stable allelic effect regardless of field conditions.

### 3.8. Relationship between phyllochron and duration of the CP (Z39-Z65)

Relationships between the duration of pre-anthesis phases and phyllochron varied across environments (Figure 6). Under controlled conditions, the duration of the critical period (CP; Z39–Z65) was positively associated with phyllochron in CS (R² = 0.35, P < 0.001), WL (R² = 0.03, P = 0.026), and WS (R² = 0.06, P = 0.016), but not in CL. Similarly, Z31–Z65 duration was positively associated with phyllochron in CL (R² = 0.04, P = 0.009), CS (R² = 0.59, P < 0.001), and WS (R² = 0.28, P < 0.001), but not in WL. The strongest associations for both phases occurred under short-day environments (CS and WS), where phyllochron explained up to 59% of the variation in phase duration.

**Figure 6.**
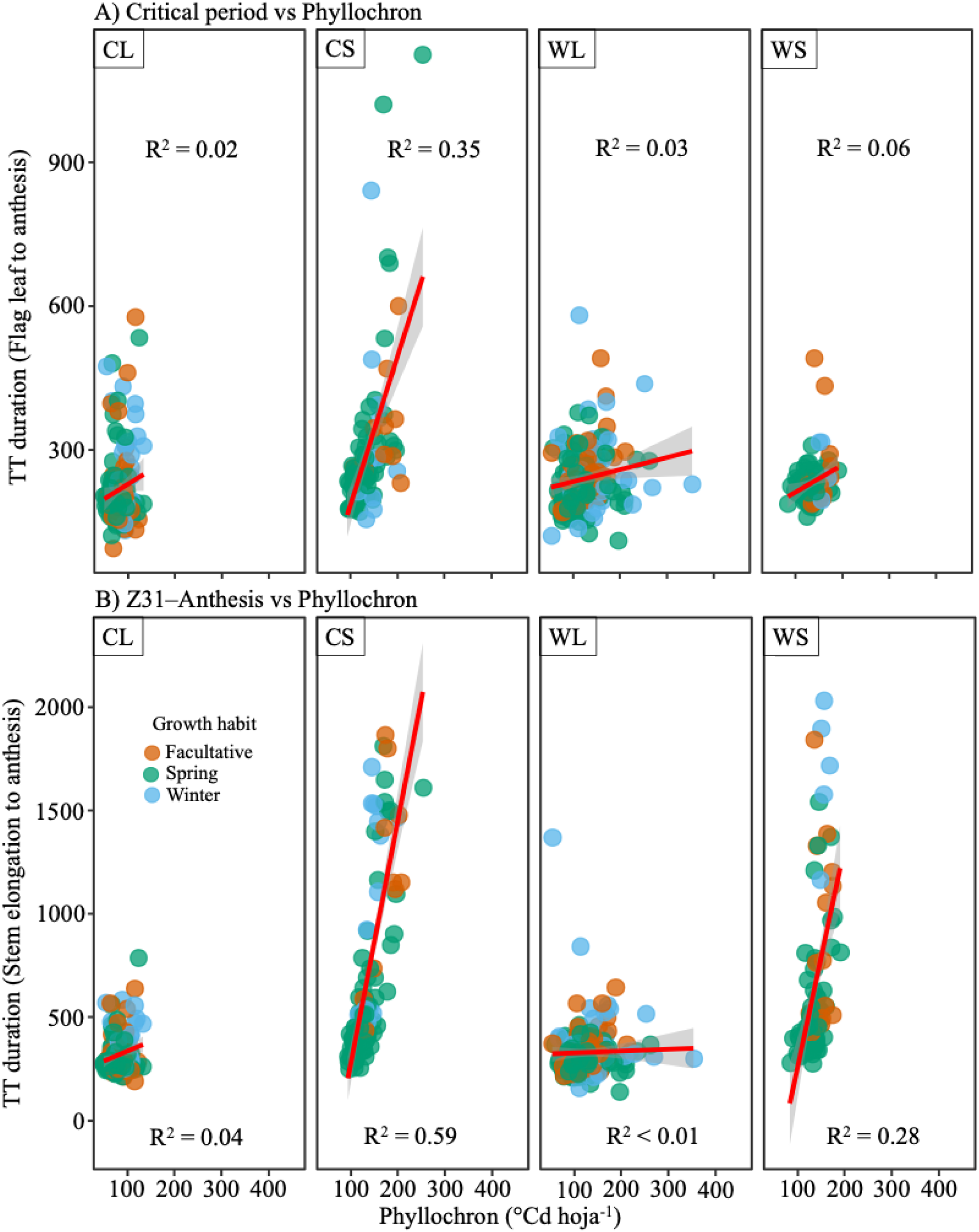
Relationships between phyllochron (°Cd leaf^−1^) and (a) the duration of the critical period (flag leaf emergence to anthesis) and (b) the duration of stem elongation (Z31 to anthesis) across four controlled environments (CL, CS, WL, and WS). Points represent individual genotypes and colors indicate growth habit (facultative, spring, and winter). Red lines show fitted linear regressions with 95% confidence intervals (grey shading). The coefficient of determination (R²) for each environment is shown within each panel. The small R² values (0.03–0.06) in several treatments indicate negligible explanatory power.

The proportion of the pre-anthesis phase occupied by the critical period (Z39–Z65 / Z31–Z65) showed a strong negative relationship with phyllochron under short-day treatments, CS (R² = 0.37, P < 0.001) and WS (R² = 0.38, P < 0.001), but no relationship under CL or WL (R² < 0.01) (Figure S4-A). In the field, this relationship was weak in July (R² = 0.14) and August (R² = 0.06) and absent in May (R² < 0.01); the September environment was not evaluated because the Haun stage was not recorded in that sowing (Figure S4-B).

Similarly, when analyzing the absolute durations under field conditions, neither the duration of the critical period (Z39–Z65) nor the Z31-to-anthesis phase showed a significant association with phyllochron (P > 0.05). These field analyses were restricted to a subset of 15 contrasting genotypes, which likely limited the statistical power to detect consistent trait relationships. Therefore, the lack of significant associations in the field should be considered inconclusive rather than evidence of a true absence of relationship.

## 4. Discussion

### 4.1. Pre-anthesis phases differ in their sensitivity to photoperiod and vernalization

Pre-anthesis development responded to both genotype and environment, but the response depended on the phase. In the controlled environment (CE), Z31–Z65 ranged from 295 to 1,488 °Cd among habit-by-environment means and was significantly affected by habit, environment, and their interaction, whereas Z39–Z65 and Z45–Z65 differed among environments but not among growth habits. This agrees with evidence that sensitivity to photoperiod and vernalization differs among phases (González et al., 2002; Slafer and Rawson, 1996; Whitechurch and Slafer, 2002) and with the partially independent genetic control of leaf and spikelet initiation and stem elongation in wheat (Borràs-Gelonch et al., 2012; Slafer and Rawson, 1994), although phase boundaries in these studies were primarily based on developmental landmarks such as terminal spikelet, with Zadoks stages also used to define subphases in Borràs-Gelonch et al. (2012). Because the durations are nested and share the same endpoint, the stronger response of Z31–Z65 than of Z39–Z65 indicates that most of the response between stem elongation and flag leaf emergence (Z31–Z39), before the CP. This should not be interpreted as a specific sensitivity of stem elongation per se as early this period largely corresponds to the emergence of the last leaves, so its duration depends on final leaf number and phyllochron, which are set earlier by photoperiod and vernalization effects on apical transitions (Brown et al., 2026). Likewise, the absence of a habit effect on Z39–Z65 does not demonstrate insensitivity, because its high residual variance limits statistical power.

Genotypes with similar anthesis dates may therefore differ in how developmental time is distributed among pre-anthesis phases (Roychowdhury et al., 2023). Consequently, a longer pre-anthesis period does not necessarily translate into a longer critical period, as the additional time may be allocated to developmental phases preceding spike growth. This is key to the proposal that modifying photoperiod sensitivity during stem elongation could extend the CP, and in turn increase grain number, without delaying flowering (Slafer et al., 2001). Higher grain number has been associated with a longer stem elongation phase in wheat (García et al., 2011). Additionally, grain number depends on floret survival, which is related to spike dry-matter accumulation during stem elongation (Bicego et al., 2024; Duan et al., 2018), and we observed this mostly lies between stem elongation and flag leaf emergence, which precedes Z39–Z65. However, a longer early stem-elongation period results in greater spike growth and floret survival remains to be tested. Interestingly, when each habit was evaluated in its optimal sowing window, Z39–Z65 was longer in winter genotypes sown in May (∼260 °Cd) than in spring genotypes sown in August (∼190 °Cd). Thus, although Z39–Z65 was more conserved than Z31–Z65 across environments, it was not invariant among habits, which suggests that the CP is conserved but not fixed.

### 4.2. Variance components and heritability of phase durations: implications for breeding

The heritability of phases of Z39-Z65 (critical period) and Z45-Z65 contrasted as it was shown by the components of variance. The critical period had the lowest heritability among the analyzed phases, whereas the shorter Z45–Z65 phase was moderate and stable (0.43–0.46). Z39–Z65 was dominated by residual variance, which accounted for most of its variation, consistent with the much lower heritability of flag leaf-to-anthesis duration relative to other pre-anthesis phases (Borràs-Gelonch et al., 2012). Duration alone does not explain this pattern, because Z45–Z65 is shorter than Z39–Z65 yet more heritable. Three alternatives are more plausible. First, scoring error may be concentrated in Z39, which is harder to assess visually in dense canopies than booting, and would add residual variance that dilutes the genetic signal in Z39–Z65. Second, the sub-phases Z39–Z45 and Z45–Z65 may covary negatively (genotypes that take longer to reach booting may reach anthesis faster), which would reduce the genetic variance of their sum. Neither explanation could be tested with the present data. A third, physiological possibility is that the duration of Z45–Z65 is less sensitive to environmental fluctuations than that of Z39–Z45. If so, greater environmental sensitivity of the earlier phases could contribute to the higher residual variance observed for the overall Z39–Z65 period.

In contrast to the CP, G×E contributed much more to Z31–Z65 in the CE (74.5 %) than in the field (13.5 %), and the heritability of the genotype main effect showed the expected reciprocal pattern (0.16 and 0.69). A plausible explanation is the greater environmental contrast imposed by the controlled-environment treatments, which combined photoperiod and temperature conditions that were more extreme than those generally experienced under field conditions. This may have amplified differences in genotype responses and contributed to the greater G×E contribution observed in the CE. Consistent with this interpretation, group means for Z31–Z65 ranged from 295 to 1,488 °Cd in the CE, compared with 329 to 829 °Cd in the field. However, this explanation remains a hypothesis because temperature, replication, and year also differed between experimental settings. However, growth habit and its interaction with environment were fitted as fixed effects, so G×E in the CE is within-habit, and a range effect would not fully explain it. This suggests that genotypes of the same habit differ in sensitivity, possibly through alleles not captured by the habit classification. G×E also dominated, and genotypic contributions were small, in a durum wheat RIL population (Sanna et al., 2014), and the strong environmental influence on stem-elongation duration limited selection for this trait in wheat genetic populations (García et al., 2011). G×E variance in the CE may also reflect scale heterogeneity: the model assumed a common G×E variance, whereas the standard deviation of Z31–Z65 ranged from ≈60–210 °Cd in CL/WL to ≈260–555 °Cd in CS/WS (Table 2), and genotypes that did not reach anthesis could not be analyzed, which truncates the variance in the most restrictive treatments.

*Eps* effects may also contribute in the field. Thermal time assumes a common temperature response across genotypes, but *Eps* alleles differ in cardinal temperatures. *ELF3*, the likely candidate for *Eps-D1*, interacts with temperature, and the Eps effect increases as temperature decreased, mainly during the late reproductive phase (Ochagavía et al., 2019). Thermal-time durations in late phases may therefore retain temperature-dependent genotypic differences across sowing dates, which would add to G×E and reduce heritability. This cannot explain G×E among CE treatments, where temperature was nearly constant.

For breeding, Z31–Z65 can be selected in the field, but the selection response for Z39–Z65 is likely to be limited. Z45–Z65, with moderate and stable heritability (0.43–0.46), may be a more reliable indirect selection target for late reproductive development. Whether lengthening it increases spike dry-matter accumulation and floret survival, and whether it can be modified independently of anthesis date, remains to be tested.

### 4.3. Genetic architecture of phase durations

GWAS revealed a mixed architecture: most loci showed both a general effect and environment-dependent modulation, rather than being purely environment-specific. The main exception was a highly stable region on chromosome 3A. Its effect was strongly positive on the overall vegetative phase (Z31–Z65) but minimal on the critical and late phases (Z39–Z65 and Z45–Z65), indicating that this locus mainly lengthens the period between stem elongation and flag leaf emergence without delaying flowering.

The signs of allelic effects partly address hypothesis (iii). Effects on Z39–Z65 and Z45–Z65 mostly shared the same sign, which is partly expected because Z45–Z65 is nested within Z39–Z65. In contrast, a subset of loci had opposite signs for Z31–Z65 and Z39–Z65. For such loci, the allele lengthens one sub-phase at the expense of the other, i.e., it shifts the position of Z39 within the phase. Another distinct subset of loci showed almost no effect on total phase but opposite effects on Z39–Z65, redistributing developmental time without altering the anthesis date, as proposed by Slafer et al. (2001). The CP phase therefore shows a different balance of genetic and environmental variance and a partly distinct architecture.

Associations near major flowering genes were rare: only 2A (41.2 Mb) lies within 4.3 Mb of *Ppd-A1*. This is consistent with evidence that *Ppd-A1* and *Ppd-B1* polymorphisms do not fully explain phenological variation in wheat populations and that heading time is also controlled by loci on other chromosomes, including 3A (Griffiths et al., 2009). Several non-exclusive explanations apply: the kinship matrix may absorb effects of loci structured among growth habits, the array density (about 5,700 SNP) may not tag the major genes, the PCR markers are binary with limited variation, and the CS/WS analysis has low power. *Ppd-1* regulates a network with several outputs in the developing inflorescence (Gauley et al., 2024), which could allow other loci to modulate phase duration and spike traits through different routes; this remains to be tested, for example by screening associated regions for orthologues of *PDB1* and *ALOG1*.

### 4.4. Phyllochron is plastic and complementary driver of phase duration

While the genetic analysis highlighted the primary drivers of phase durations, leaf appearance rate (phyllochron) acted as a complementary physiological mechanism. Phyllochron was highly plastic, ranging from 82 to 163 °Cd leaf⁻¹ in the CE and 80 to 94 °Cd leaf⁻¹ in the field. Because temperature was nearly constant in the CE, this variation likely reflects photoperiod and vernalization effects, although differences in daily light integral cannot be excluded.

The association between phase duration and phyllochron was strongly environment-dependent. It was substantial under short-day treatments (CS and WS) for the overall vegetative phase (Z31–Z65), but weaker or negligible for the critical period (Z39–Z65) under long days (Figure S4). For Z31–Z65, a partly mechanical link is expected because leaves emerge until Z39, so the duration of the pre-Z39 period depends on how many leaves still need to emerge and their phyllochron. This is supported by the negative relationship between Z39–Z65/Z31–Z65 proportion under CS and WS and phyllochron, supporting that environments with a longer phyllochron expand the early part of stem elongation proportionally more than the critical period itself.

For Z39–Z65, after leaf emergence ends, the association more likely reflects a common developmental rate in environments with the widest phenotypic range than a causal effect of leaf appearance. This aligns with evidence that leaf appearance and later phases can be genetically decoupled (Borràs-Gelonch et al., 2012; Prieto et al., 2020). Thus, phyllochron modulates phase duration primarily by expanding the early vegetative buffer (before Z39), but it is not the main driver of the critical period. This plasticity is relevant for crop models that treat phyllochron as a fixed parameter, suggesting that gene-informed frameworks linking apical development and leaf appearance rate offer a more promising route.

### 4.5. Limitations

Most associations are suggestive, were not validated externally, and their effects are likely inflated. The CS/WS GWAS used 76 genotypes with minor allele frequencies of 5–13 %, and its very large effects (up to +728 °Cd) and identical effects of neighboring SNPs suggest few independent haplotypes and possible confounding with growth habit. The CE treatments were run in different years, and in the September 2024 environment, which combined two sowings, genotype source and sowing date were partially confounded. Zadoks stages introduce error in short durations, spike dry weight was not measured, and field phyllochron rests on 15 genotypes. In addition, each controlled-environment treatment was run once, plants grew in small cells (≈0.17 L) under photoperiods that also differed in daily light integral, and genotypes that did not reach anthesis under CS/WS could not be analyzed. The field experiments were conducted at a single site, and neither yield nor grain number was measured.

## 5. Conclusions

In a panel of 182 bread wheat genotypes evaluated under controlled and field environments, pre-anthesis development was divided into phases (Z31–Z65, Z39–Z65, and Z45–Z65) with distinct environmental and genetic control. The duration from stem elongation to anthesis (Z31–Z65) was highly responsive to photoperiod and vernalization, with most of this response concentrated before the critical period. The critical period (Z39–Z65) was nearly constant in facultative genotypes sown in May and September (254 and 250 °Cd), despite a large difference in Z31–Z65 duration (812 vs. 424 °Cd). Under their optimal sowing windows, winter and facultative genotypes had a critical period 59–68 °Cd longer than spring genotypes. However, Z39–Z65 showed high residual variance and low heritability. In contrast, the shorter booting-to-anthesis phase (Z45–Z65) had moderate, stable heritability (0.43–0.46), making it a more reliable selection target than the critical period itself.

Phyllochron was associated with phase duration in an environment-dependent manner, mainly in short-day treatments, which is consistent with a complementary role in lengthening the early part of the cycle rather than the critical period. GWAS detected mostly environment-specific associations, but one region on chromosome 3A had a stable effect across sowing dates and phases without significant QTL × E interaction. These results support hypothesis (ii), that genetic variance differs among phases, and partly hypotheses (i) and (iii). Differences in phase duration can be exploited to increase yield potential.

## Acknowledgements

We thank the valuable help of Jorge Blanco, Carolina Rojas and Cristóbal Castro, who assisted in the development measurements. We also thank Beatriz Shibar for her support at the Crop Physiology Lab and Sebastián Cárdenas for his support with experiment management.

## CRediT authorship contribution statement

**Franklin Santos:** Writing – review & editing, Writing – original draft, Visualization, Methodology, Investigation, Data acquisition, Data curation, Formal analysis. **Daniel Calderini:** Writing – review & editing, Visualization, Validation, Methodology, Conceptualization. **Sadi Werner:** Writing – review & editing, Methodology, Investigation. **Luciano Cabrera:** Writing – review & editing, Visualization, Formal analysis. **Daniela Bustos-Korts:** Writing – review & editing, Validation, Supervision, Resources, Project administration, Funding acquisition, Methodology, Conceptualization.

## Declaration of Competing Interest

The authors declare that they have no known competing financial interests or personal relationships that could have appeared to influence the work reported in this paper.

**Appendix A. Supplementary material**

## Data availability

Data will be made available on request.

