## Appendix A. Supplementary material for "Pre-anthesis phases of wheat differ in their genetic and environmental control: implications for the critical period"

**Table S1a.** Sowing dates, genotypes evaluated, and field environments used for the panel.

| Growing season | Field environment | Sowing date | Genotypes sown | No. of genotypes | Notes |
| --- | --- | --- | --- | --- | --- |
| 2024–2025 | September 2024 | 13 Sep 2024 | First group of the panel | 136 | Both September sowings were combined into one environment for analysis |
| 2024–2025 | September 2024 | 25 Sep 2024 | Remaining genotypes with late-arriving seed | 46 | Complementary subset of the 182-genotype panel |
| 2025–2026 | May 2025 | 20 May 2025 | All panel genotypes | 182 | All entries sown on the same day |
| 2025–2026 | July 2025 | 3 Jul 2025 | All panel genotypes | 182 | All entries sown on the same day |
| 2025–2026 | August 2025 | 18 Aug 2025 | All panel genotypes | 182 | All entries sown on the same day |

Note: The 136 and 46 genotypes sown in September 2024 are complementary subsets of the 182-genotype panel (136 + 46 = 182). Therefore, the two September 2024 sowings were not treated as independent environments.

**Table S1.** SNPs associated with the duration of pre-anthesis phases (thermal time from Z31, Z39 and Z45 to Z65) under FC. Only SNPs with $-\log10(p) \geq 3$ are shown. MAF, minor allele frequency; common-effect p, p-value of the effect shared across four sowing dates; QTL×E p, p-value of the QTL-by-sowing-dates interaction.

| Chr | SNP | Pos (Mb) | MAF | LOD | Common effect (P-Value) | QTL×E (P-Value) |
|---|---|---|---|---|---|---|
| 1A | GENE-0032_895 | 113.336248 | 0.09770115 | 3.16530811 | 0.003434573 | 0.007910232 |
| 1B | BS00074962_51 | 16.381367 | 0.05172414 | 3.01378555 | 0.008737063 | 0.0061983 |
| 1B | BS00093740_51 | 127.08889 | 0.12643678 | 4.19357132 | 0.0000759 | 0.010145909 |
| 1B | AX-110434413 | 207.340502 | 0.16091954 | 3.60106696 | 0.00000497 | 0.145057756 |
| 1B | AX-158545079 | 644.777899 | 0.41954023 | 5.30021148 | 0.032415584 | 0.0000147 |
| 2B | BS00070861_51 | 642.924406 | 0.06321839 | 3.37788744 | 0.055623947 | 0.000870239 |
| 2B | BS00026037_51 | 803.255605 | 0.22988506 | 3.09672891 | 0.581457133 | 0.000485234 |
| 3A | Tdurum_contig56373_348 | 644.863708 | 0.17241379 | 3.3179314 | 0.00000406 | 0.247576317 |
| 3B | AX-110517995 | 538.005161 | 0.18965517 | 3.00693853 | 0.092239624 | 0.001517589 |
| 3D | AX-158580386 | 412.165964 | 0.06896552 | 3.14281331 | 0.51334751 | 0.000455305 |
| 4A | BS00064269_51 | 615.709666 | 0.18965517 | 4.04214127 | 0.14188828 | 0.000105477 |
| 4B | AX-158564519 | 27.303991 | 0.21264368 | 3.0146691 | 0.46432311 | 0.000642865 |
| 5A | BobWhite_c5457_1440 | 505.453005 | 0.45402299 | 3.01304521 | 0.005067782 | 0.008658306 |
| 5A | wsnp_Ex_c2526_4715978 | 619.118581 | 0.3908046 | 3.08559552 | 0.060891936 | 0.001615747 |
| 5A | AX-111119550 | 620.149026 | 0.3908046 | 3.35503892 | 0.064012547 | 0.000842105 |
| 5A | AX-94723827 | 678.693015 | 0.10344828 | 3.45545452 | 0.073047781 | 0.000616207 |
| 5B | AX-158525400 | 653.495056 | 0.05172414 | 3.14297987 | 0.175549076 | 0.000767121 |
| 7D | TGWA25K-TG0178 | 642.675365 | 0.05747126 | 3.1773191 | 0.82478905 | 0.000364008 |

**Table S2.** Allelic effect of the SNPs in Table S1 on the duration of pre-anthesis phases (Z31–Z65, Z39–Z65 and Z45–Z65) for each environment (September 2024; May, July and August 2025) under FC. Effects are expressed in °Cd; positive values indicate a longer phase and negative values a shorter phase.

| SNP | Sep 2024 | | | May 2025 | | | Jul 2025 | | | Aug 2025 | | |
|---|---|---|---|---|---|---|---|---|---|---|---|---|
| | **Z31–Z65** | **Z39–Z65** | **Z45–Z65** | **Z31–Z65** | **Z39–Z65** | **Z45–Z65** | **Z31–Z65** | **Z39–Z65** | **Z45–Z65** | **Z31–Z65** | **Z39–Z65** | **Z45–Z65** |
| GENE-0032_895 | 28.94 | 41.83 | 46.72 | 0.87 | -5.69 | 6.47 | 19.66 | 8.66 | 12.66 | 29.31 | 11.13 | 10.67 |
| BS00074962_51 | 29.28 | 11.84 | 18.71 | 82.76 | -42.29 | -26.44 | 19.09 | 6.28 | 8.32 | 88.57 | 15.14 | 20.93 |
| BS00093740_51 | 0.43 | 28.8 | 35.59 | 8.41 | 4.79 | 21.04 | 1.28 | 12.06 | 16.27 | 24.93 | 15.59 | 11.62 |
| AX-110434413 | 39.49 | 24.93 | 30.04 | 2.47 | 14.74 | 20.49 | 6.27 | 10.51 | 13.88 | 38.52 | 12.1 | 13.19 |
| AX-158545079 | -1.84 | 3.32 | 4.77 | 21.94 | 0.38 | 4.22 | -18.31 | -14.36 | -10.03 | 3.17 | -10.82 | -9.47 |
| BS00070861_51 | 12.3 | 25.46 | 33.4 | 45.02 | 28.18 | -9.79 | 77.31 | -6.34 | -8.12 | 47.84 | 16.27 | 10.15 |
| BS00026037_51 | -42.28 | -1.31 | -2.99 | -7.83 | -6.09 | -13.2 | -2.68 | 5.94 | 1.57 | 1.98 | 17.46 | 9.43 |
| Tdurum_contig56373_348 | 90 | 10.13 | 8.46 | 75.07 | 0.2 | 1.14 | 43.28 | 7.06 | 8.08 | 105.45 | 15.09 | 14.54 |
| AX-110517995 | 14.41 | -1.87 | -4.79 | -8.42 | 2.22 | 6.5 | 7.35 | 22.11 | 17.09 | -3.59 | -2.42 | -4.89 |
| AX-158580386 | 69.89 | -23.25 | -16.64 | -48.1 | -8.51 | -24.77 | -15.96 | 16.83 | 11.34 | 12.38 | 5.82 | 3.32 |
| BS00064269_51 | 42.06 | 11.94 | 9.13 | 102.7 | -4.05 | 4.09 | 40.54 | -5.09 | -6.53 | 47.07 | -3.76 | -4.99 |
| AX-158564519 | -9.87 | 16.56 | 11.57 | -31.53 | 3.86 | -5.26 | -0.82 | 10.11 | 4.94 | -28.29 | 15.55 | 6.32 |
| BobWhite_c5457_1440 | -31.77 | 1.14 | 13.21 | -47.74 | 22.39 | 24.37 | -10.15 | 13.99 | 15.39 | -8.44 | 5.75 | 3.13 |
| wsnp_Ex_c2526_4715978 | 11 | 4.69 | 2.23 | -3.47 | -18.22 | -8.74 | 4.47 | 3.15 | 3.17 | 26.01 | 11.03 | 10.86 |
| AX-111119550 | 16.58 | 9.25 | 4.45 | -3.89 | -19.5 | -9.71 | 9.58 | 2.43 | 1.84 | 27.58 | 11.91 | 10.68 |
| AX-94723827 | 8.32 | 7.42 | -7.63 | -16.5 | 25.71 | 7.22 | -49.02 | -14.18 | -14.65 | -24.31 | 0.1 | -1.8 |
| AX-158525400 | 50.76 | 60.55 | 74.82 | -41.8 | 25.96 | 35.05 | -31.09 | 1.43 | 6.77 | 11.87 | -13.21 | -0.14 |
| TGWA25K-TG0178 | -59.36 | 21.39 | 12.62 | -59.32 | 34.6 | 36.06 | -48.2 | 7.18 | 2.74 | -82.74 | -7.44 | 3.35 |

**Table S3.** SNPs associated with CL and WL measured from Z31, Z39 and Z45 to Z65 under CE. Only SNPs with $-\log10(p) \geq 3$ are shown. Effects are expressed in °Cd; MAF, minor allele frequency; common-effect p, p-value of the effect shared across treatments; QTL×E p, p-value of the QTL-by-treatment interaction.

| Chr | SNP | Pos (Mb) | MAF | LOD | Common effect (P-Value) | QTL×E (P-Value) | CL | | | WL | | |
|---|---|---|---|---|---|---|---|---|---|---|---|---|
| | | | | | | | **Z31–Z65** | **Z39–Z65** | **Z45–Z65** | **Z31–Z65** | **Z39–Z65** | **Z45–Z65** |
| 1A | AX-89427262 | 588.411425 | 0.19161677 | 3.47363025 | 0.001310005 | 0.011591 | 40.13 | 28.52 | 24.25 | 99.24 | 34.65 | 15.45 |
| 1B | AX-95659642 | 523.923063 | 0.06586826 | 3.43099233 | 0.336652893 | 0.00023 | -23.66 | -29.46 | -35.92 | -7.28 | 11.88 | -26.36 |
| 2A | wsnp_Ex_c2033_3814035 | 41.197118 | 0.1736527 | 4.47289682 | 0.458960514 | 1.62E-05 | 41.22 | 12.9 | 6.19 | 30.44 | -16.87 | -21.08 |
| 2D | AX-158575831 | 439.847843 | 0.07784431 | 4.17765699 | 0.921979432 | 2.57E-05 | -38.06 | -40.3 | -53.8 | 93.24 | -2.42 | -16.29 |
| 3A | AX-158612697 | 753.023387 | 0.10778443 | 4.07749189 | 0.253188528 | 5.83E-05 | -10.49 | -19.33 | -24.89 | 113.35 | 31.27 | 1.01 |
| 3B | AX-94975215 | 851.571685 | 0.09580838 | 3.32629942 | 0.604374394 | 0.000221 | -14.49 | -22.68 | -28.51 | 45.54 | 49.96 | 16.08 |
| 3D | AX-158580386 | 412.165964 | 0.07185629 | 5.31719821 | 0.685115499 | 1.83E-06 | 9.3 | -19.13 | -30.83 | 86.93 | -5.12 | -31.36 |
| 4B | Tdurum_contig50861_106 | 643.914243 | 0.1257485 | 3.96922225 | 0.006201372 | 0.001141 | 4.43 | -3.97 | -10.38 | 102.43 | 70.61 | 52.19 |
| 4B | Tdurum_contig50861_532 | 643.915299 | 0.14371258 | 3.62739239 | 0.055220888 | 0.000482 | -1.9 | -7.87 | -10.36 | 108.56 | 76.8 | 55.63 |

**Table S4.** SNPs associated with CS and WS measured from Z31, Z39 and Z45 to Z65 under CE. Only SNPs with $-\log10(p) \geq 3$ are shown. Effects are expressed in °Cd; MAF, minor allele frequency; common-effect p, p-value of the effect shared across treatments; QTL×E p, p-value of the QTL-by-treatment interaction.

| Chr | SNP | Pos (Mb) | MAF | LOD | Common effect (P-Value) | QTL×E (P-Value) | CS* | | | WS* | | |
|---|---|---|---|---|---|---|---|---|---|---|---|---|
| | | | | | | | **Z31–Z65** | **Z39–Z65** | **Z45–Z65** | **Z31–Z65** | **Z39–Z65** | **Z45–Z65** |
| 2A | wsnp_Ex_rep_c108004_91402649 | 775.857704 | 0.13157895 | 3.32423107 | 0.250478667 | 0.000354 | -117.48 | -48.34 | -44.7 | 382.44 | 17.22 | 4.35 |
| 2B | BS00070900_51 | 27.541442 | 0.06578947 | 3.09635862 | 0.006419731 | 0.008144 | -117.37 | -38.77 | -20.86 | 586.57 | 34.39 | 25.26 |
| 2B | AX-95087261 | 803.140298 | 0.10526316 | 4.50332379 | 0.424936913 | 1.58E-05 | -59.79 | -33.05 | -39.46 | 714.85 | 7.28 | -10.34 |
| 2D | RAC875_c29079_177 | 622.559829 | 0.06578947 | 3.94877895 | 0.000081 | 0.033156 | 34.85 | 130.67 | 58.86 | 154.78 | 43.13 | 38.23 |
| 3A | AX-158523315 | 493.347467 | 0.07894737 | 3.09444306 | 0.014411573 | 0.004493 | 531.85 | 62.75 | 1.42 | 495.15 | 16.13 | -18.6 |
| 3A | AX-158557697 | 640.602236 | 0.10526316 | 4.95280207 | 0.00000168 | 0.074006 | 136.99 | 2.1 | 4.92 | 295.24 | 43.55 | 33.33 |
| 3A | AX-158541281 | 643.181035 | 0.10526316 | 4.95280207 | 0.00000168 | 0.074006 | 136.99 | 2.1 | 4.92 | 295.24 | 43.55 | 33.33 |
| 3A | Tdurum_contig56373_348 | 644.863708 | 0.10526316 | 4.95280207 | 0.00000168 | 0.074006 | 136.99 | 2.1 | 4.92 | 295.24 | 43.55 | 33.33 |
| 3A | AX-89724344 | 684.191555 | 0.06578947 | 4.34179894 | 0.0000455 | 0.021291 | 173.25 | -13.83 | -20.24 | 668.13 | 34.39 | 20 |
| 3A | AX-94905626 | 700.862778 | 0.05263158 | 3.90630487 | 0.105210668 | 0.000158 | -278.29 | -106.47 | -39.38 | 727.9 | 24.11 | 5.69 |
| 3A | BS00022424_51 | 701.967967 | 0.06578947 | 3.65835434 | 0.250253652 | 0.00016 | -194.88 | -58.65 | -45.14 | 693.94 | 11.83 | 2.99 |
| 3B | AX-109331529 | 505.932594 | 0.05263158 | 4.42289521 | 0.001282598 | 0.001386 | -200.64 | -66.21 | -27.26 | 385.49 | 52.99 | 46.39 |
| 3B | BS00067748_51 | 678.120757 | 0.11842105 | 4.56857213 | 0.0000103 | 0.042405 | 101.23 | -10.7 | -0.63 | 383.02 | 40.11 | 22.44 |
| 3D | Kukri_c2289_635 | 599.978015 | 0.11842105 | 3.71521593 | 0.115039867 | 0.000233 | -7.7 | -10.77 | -18.48 | 567.61 | 14.6 | -14.8 |
| 4B | AX-158582452 | 603.510533 | 0.23684211 | 3.26712921 | 0.010221063 | 0.003898 | 131.1 | 48.13 | -11.05 | 10.4 | -23.98 | -20.17 |
| 5D | AX-94976637 | 374.164175 | 0.05263158 | 3.94781614 | 0.000382976 | 0.010279 | -147.3 | -25.06 | -29.99 | 126.07 | -47.85 | -54.07 |
| 6A | AX-95175683 | 9.006256 | 0.07894737 | 4.0766344 | 0.04246482 | 0.000204 | -174.5 | -63.55 | -21.09 | 708.79 | 25.51 | 6.39 |
| 6A | Tdurum_contig56431_637 | 9.276024 | 0.07894737 | 4.0766344 | 0.04246482 | 0.000204 | -174.5 | -63.55 | -21.09 | 708.79 | 25.51 | 6.39 |
| 6A | AX-158527623 | 10.379442 | 0.07894737 | 4.0766344 | 0.04246482 | 0.000204 | -174.5 | -63.55 | -21.09 | 708.79 | 25.51 | 6.39 |
| 6A | BS00046046_51 | 146.129591 | 0.09210526 | 3.31703279 | 0.005221166 | 0.005756 | -103.28 | -28.25 | -23.99 | 337.93 | 34.72 | 26.31 |
| 6A | AX-158552161 | 407.956527 | 0.09210526 | 3.31703279 | 0.005221166 | 0.005756 | -103.28 | -28.25 | -23.99 | 337.93 | 34.72 | 26.31 |
| 6D | AX-95228053 | 314.857781 | 0.10526316 | 3.55676581 | 0.012786336 | 0.001689 | -117.73 | -39.33 | -26.91 | 423.79 | 31.56 | 14.96 |
| 7A | AX-158567189 | 40.180539 | 0.05263158 | 4.09596009 | 0.000779132 | 0.004278 | -187.35 | -48.36 | -9.12 | 603.6 | 34.07 | 33.81 |
| 7D | AX-158568194 | 561.040001 | 0.09210526 | 3.95590448 | 0.302150664 | 7.03E-05 | -20.88 | -20.5 | -42.74 | 668.76 | 15.99 | -10.26 |

*Positive effects indicate that the allele carried by the minor-frequency genotype increases the trait

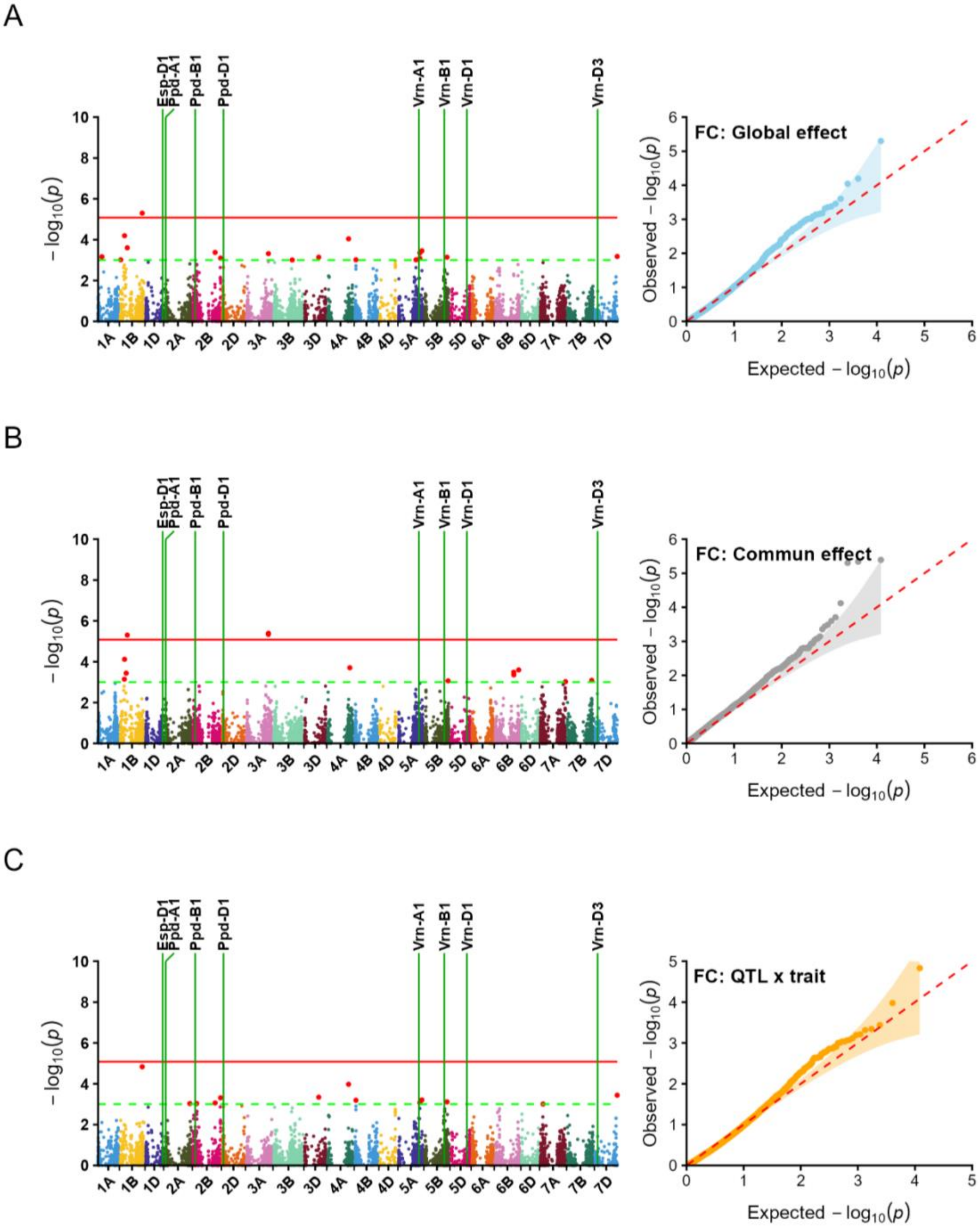


**Figure. S1.** Manhattan and QQ plots of the multi-environment GWAS for the duration of pre-anthesis phases (from Z31, Z39 and Z45 to Z65) under FC, across four sowing dates. (A) Global effect, (B) common-effect and (C) QTL×E interaction. In the Manhattan plots, each point is a SNP positioned along the 21 chromosomes (1A–7D). The dashed green line marks the suggestive threshold ($-\log10\ p = 3$), the solid red line the Bonferroni threshold ($-\log10\ p = 5.06$), and red points indicate SNPs above the suggestive threshold. Vertical green lines show the positions of the major flowering-time genes (Eps-D1, Ppd-A1, Ppd-B1, Ppd-D1, Vrn-A1, Vrn-B1, Vrn-D1 and Vrn-D3). In the QQ plots, the dashed red line is the expectation under no association, and the shaded band is the confidence interval.

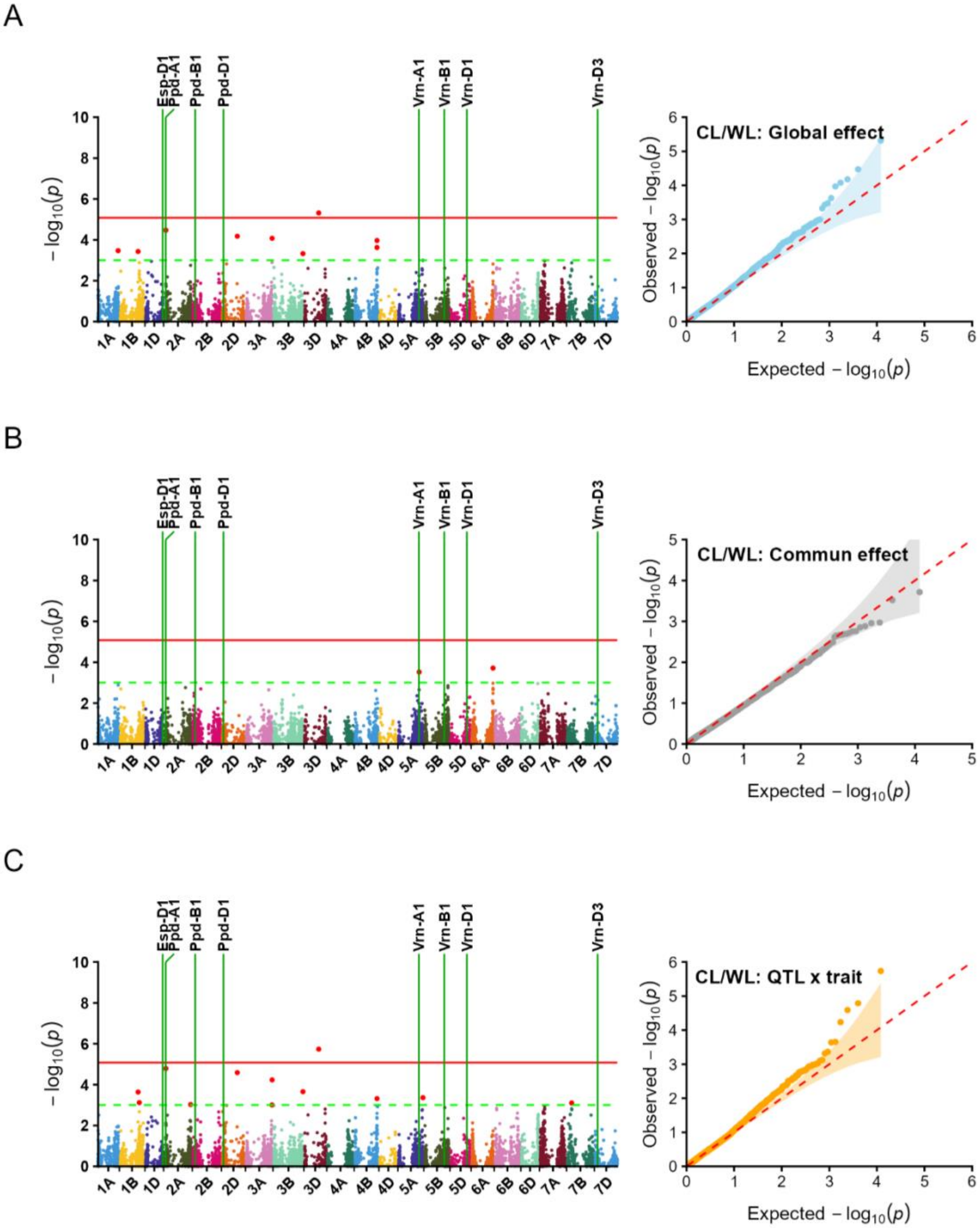


**Figure. S2.** Manhattan and QQ plots of the multi-environment GWAS for the duration of pre-anthesis phases (from Z31, Z39 and Z45 to Z65) for CL/WL. (A) Global effect, (B) common-effect and (C) QTL×E interaction. In the Manhattan plots, each point is a SNP positioned along the 21 chromosomes (1A–7D). The dashed green line marks the suggestive threshold ($-\log10\ p = 3$), the solid red line the Bonferroni threshold ($-\log10\ p = 5.06$), and red points indicate SNPs above the suggestive threshold. Vertical green lines show the positions of the major flowering-time genes (Eps-D1, Ppd-A1, Ppd-B1, Ppd-D1, Vrn-A1, Vrn-B1, Vrn-D1 and Vrn-D3). In the QQ plots, the dashed red line is the expectation under no association, and the shaded band is the confidence interval.

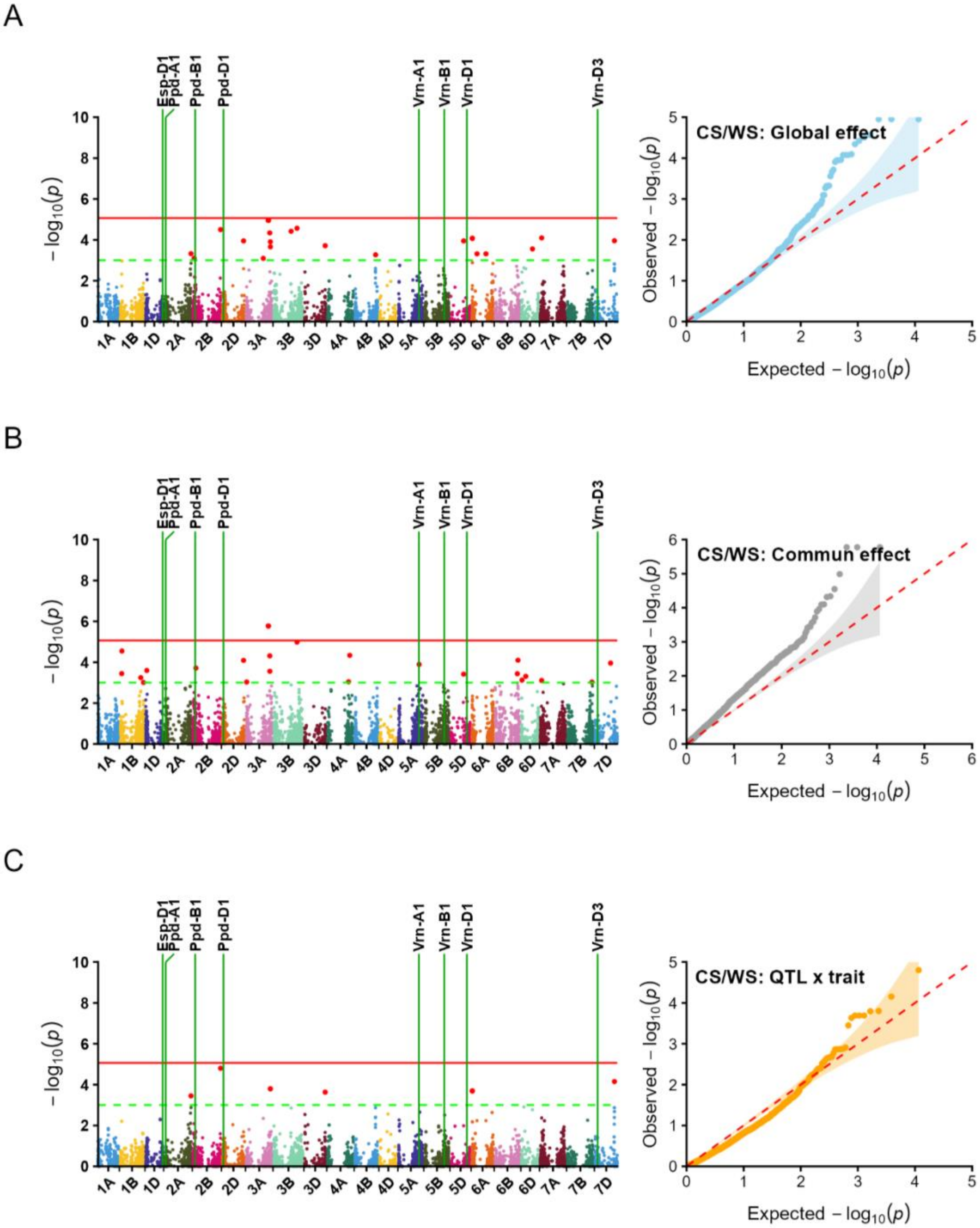


**Figure. S3.** Manhattan and QQ plots of the multi-environment GWAS for the duration of pre-anthesis phases (from Z31, Z39 and Z45 to Z65) for CS/WS. (A) Global effect, (B) common-effect and (C) QTL×E interaction. In the Manhattan plots, each point is a SNP positioned along the 21 chromosomes (1A–7D). The dashed green line marks the suggestive threshold (−log10 p = 3), the solid red line the Bonferroni threshold (−log10 p = 5.06), and red points indicate SNPs above the suggestive threshold. Vertical green lines show the positions of the major flowering-time genes (Eps-D1, Ppd-A1, Ppd-B1, Ppd-D1, Vrn-A1, Vrn-B1, Vrn-D1 and Vrn-D3). In the QQ plots, the dashed red line is the expectation under no association, and the shaded band is the confidence interval.

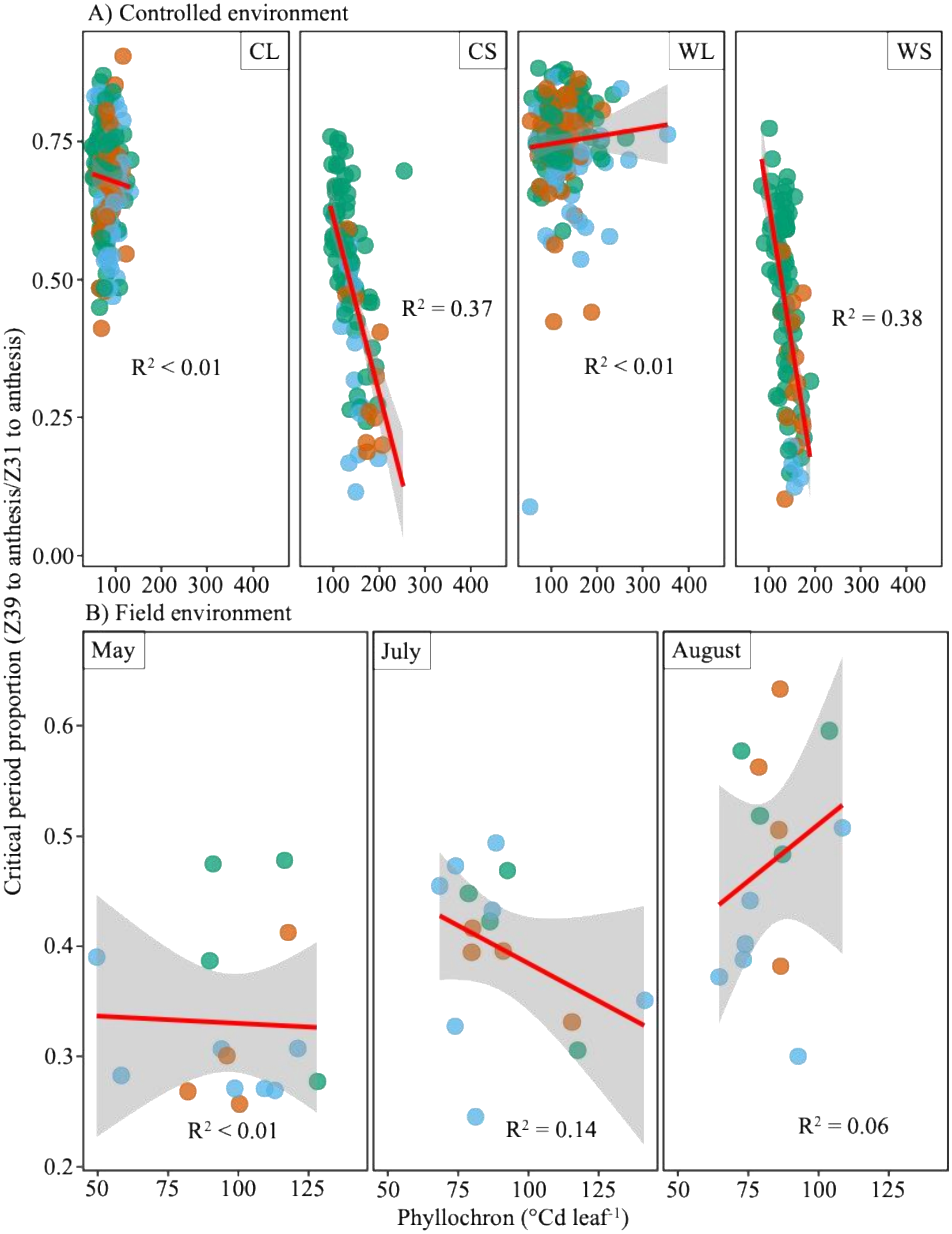


**Figure S4.** Relationship between phyllochron and the proportion of the pre-anthesis phase occupied by the critical period (Z39–Z65/Z31–Z65) under controlled and field environments. (A) Controlled environments: cold-long (CL), cold-short (CS), warm-long (WL), and warm-short (WS). (B) Field environments: May, July, and August. Each point represents an individual genotype, colored by growth habit (spring, facultative, and winter). Red lines represent fitted linear regressions with 95% confidence intervals (grey shading). The coefficient of determination ($R^2$) is shown for each environment. Phyllochron is expressed as accumulated thermal time per leaf (°Cd leaf$^{-1}$). The September 2024 field environment was not evaluated because the Haun stage was not recorded in that sowing.
